# An ultrashort DNA fluorogenic aptamer as a reporter for diverse sensing applications

**DOI:** 10.64898/2026.12.17.774966

**Authors:** Yujie He, Yui Zhu, Zhenglin Yang, Diego Fonseca-Albert, Kyle K. Le, Anusha, Wei-Ru Chen, Yuting Wu, Zeynep Korkmaz, Heather Gan, Sohyun Kim, Anh-Thu Nguyen, Saeed Seifi, Chengde Mao, Yi Lu, Hsin-Chih Yeh

## Abstract

Fluorogenic aptamers (FAPs) provide genetically or chemically programmable fluorescence reporters, but the toolbox is dominated by RNA aptamers. The few DNA FAPs (D-FAPs) available, such as Lettuce (46 nt) and 02a (54 nt), are long, which limits how they can be built into DNA-based sensing mechanisms. Here, we report Pomelo, a family of D-FAPs isolated by SELEX that activates TO1-biotin. Truncation of Pomelo produced two complementary reporter formats: Pomelo-i, a 36-nt compact scaffold for split and structure-switching sensors, and sPomelo, a 19-nt reporter whose TO1-biotin complex emits at 525 nm, a color distinct from those of existing D-FAP/fluorogen pairs. Pomelo-i enabled the detection of nucleic acids and a small-molecule target. At 19 nucleotides, sPomelo replaced dual-labeled FRET reporters in strand-displacement aptasensors for protein and glucose detection with comparable limits of detection. The sPomelo reporter was further coupled to a Li⁺-activated DNAzyme, extending its use to catalytic nucleic-acid sensing without fluorophore or quencher modifications. sPomelo forms a tetramer in complex with TO1-biotin. An AlphaFold 3 model suggested that TO1 is sandwiched between two planes, one of which is an intermolecular G-tetrad formed by two sPomelo units. Mutations at predicted TO1-proximal positions reduced fluorescence, supporting the modeled fluorogen environment. Empirical mutation scanning also yielded several brighter variants, with sPomelo-A12T producing approximately 1.9-fold higher fluorescence than the original sPomelo. Together, these results establish the Pomelo family as a compact, versatile platform for DNA-based fluorescence sensing. They also reveal the tetrameric assembly of sPomelo and provide a structural basis for further engineering.

## INTRODUCTION

Fluorogenic aptamers (FAPs) are functional nucleic acids that bind to a fluorogen and switch it on. Because the free fluorogen is nearly dark in solution, binding produces a large intensity change without washing or separation steps, making FAPs well suited to homogeneous assays and live-cell imaging^1,2^. Two decades of selection and engineering have assembled a toolbox around this principle, dominated by RNA fluorogenic aptamers (R-FAPs), which include the DFHBI-binding Spinach^3^ and Broccoli^4^ aptamers, the thiazole-orange (TO)-binding Mango family^5,6^, DFHO-binding Corn^7^ and HBC-binding Pepper^8^. The DNA side of the toolbox (D-FAPs) is far smaller, comprising the dimethylindole red and dapoxyl aptamers^9,10^, the GFP-mimicking Lettuce aptamer^11^, and, most recently, a set of TO1-biotin-binding aptamers exemplified by 02a^12^. This imbalance has practical consequences, because DNA and RNA reporters impose different design and handling requirements. In a FAP-based biosensor, the FAP is coupled to a target-recognition element so that target binding changes its fluorescence. An R-FAP placed into such an architecture imports a transcription or handling burden. In contrast, D-FAPs generally offer greater nuclease resistance than RNA reporters, are inexpensive to synthesize and modify, and are stable during storage.

Existing D-FAPs have three shortcomings as reporters in DNA sensing designs: there are few of them, they are long, and many depend on the ionic composition of the buffer. First, only a handful of D-FAPs exist, so a given sensing design has limited choice of emission color. Second, the available D-FAPs are long. The dimethylindole red and dapoxyl aptamers are 42 nt each^9,10^, Lettuce is 46 nt and folds into a four-way junction organized around a central antiparallel G-quadruplex^13^, and 02a is 54 nt^12^. A reporter of this length can be fused to a recognition element, but it is too large to serve as the complementary strand that an aptamer releases upon target binding, or as the cargo strand that a DNAzyme cleaves off. Those architectures typically use short strands of roughly 10-20 nt^14,15^, so these designs have continued to rely on conventional dual-labeled probes, whose dye and quencher modifications dominate the cost of iterating on a design. Third, many FAPs, including the Mango family and many G-rich D-FAPs, require K⁺-stabilized G-quadruplex formation and/or Mg²⁺-mediated scaffold formation to build the fluorogen pocket, making their fluorescence sensitive to the ionic composition of the buffer^16,17^. This can constrain sensor design when the buffer must be optimized for the sensor’s recognition element, rather than for the reporter, and it complicates metal-ion sensing by introducing reporter-derived interference.

Our group has previously worked toward a DNA-based solution with TO1-biotin as the fluorogen. We found that Lettuce activates TO1-biotin to give complexes roughly four-fold brighter than those formed with DFHBI-1T, built a massively parallel sequencing-chip platform for optimizing D-FAPs without prior structural information^17^, and used split-Lettuce probes with fluorescence-lifetime multiplexing to detect multiple viral RNAs simultaneously^18^. These studies show that D-FAPs can transduce recognition, but Lettuce remains buffer-sensitive and, at 46 nt, confined to nucleic-acid targets detected by fragment reassembly. A compact DNA reporter with a distinct emission color, compatible with multiple sensing mechanisms and their operating buffers, is still missing.

Here we report Pomelo, a TO1-biotin-activating D-FAP isolated by de novo SELEX^19,20^, whose fluorogenic core tolerates truncation to an unusual degree. Truncation yields two formats from a single selected sequence: Pomelo-i, a 36-nt scaffold whose accessible stem can be replaced by a recognition element, and sPomelo, a 19-nt strand that retains full activity (**Fig. 1**; ∼85-110% of the fluorescence intensity of Pomelo depending on the FAP-fluorogen ratio). sPomelo addresses these shortcomings in turn, and the first is color (**Fig. 2E**). The sPomelo/TO1-biotin complex has excitation and emission maxima at 505 and 525 nm, blue-shifted from 02a (510 and 545 nm) and Lettuce (525 and 560 nm) in complex with TO1-biotin (**Supplementary Fig. S7**), and it is red-shifted from Lettuce with its original fluorogen, DFHBI-1T (455 and 505 nm)^11^.

The second is length. At 19 nt, sPomelo is less than half the length of the D-FAPs above and falls in the 10-20 nt range of the strands used in aptamer-displacement (**Fig. 4**) and DNAzyme (**Fig. 5**) sensors, so it can take the place of the labeled strands in those designs. In strand-displacement aptasensors for SARS-CoV-2 spike protein and glucose, sPomelo replaced the labeled reporter strand with limits of detection (LODs) comparable to those of the corresponding FRET-based sensors, whereas Lettuce and Corn did not yield functional sensors in the tested glucose design. sPomelo also substituted for the dye- and quencher-modified strands of a Li⁺-activated DNAzyme, giving a label-free and lower-cost way to turn the cleavage event into a fluorescence signal, although sensitivity and selectivity still need optimization. The third is ionic dependence: the fluorescence of sPomelo/TO1-biotin saturates at low mM K⁺ and Mg²⁺ and stays relatively stable across the tested working range, whereas Lettuce, Mango II, and 02a in complex with TO1-biotin showed monotonic increases or decreases under the same conditions (**Fig. 2B**).

The 36-nt Pomelo-i supports split-fragment detection of SARS-CoV-2 cDNA and RNA with LODs in the nanomolar range, and a structure-switching turn-off sensor for L-argininamide (L-arm), which is the only turn-off sensor reported here (**Fig. 3**). We also studied the structure of sPomelo/TO1-biotin. Native gel electrophoresis indicated that the 19-nt sPomelo assembles into a tetramer (**Fig. 2A**), which builds the fluorogen pocket intermolecularly, stacking TO1 within a G-tetrad contributed by two subunits as predicted using AlphaFold 3^21^. Mutations at the predicted TO1-proximal positions reduce fluorescence, and the same scan identified a brighter single variant, sPomelo-A12T (**Fig. 6**). Together, these results define sPomelo as a 19-nt tetrameric DNA reporter short enough to be built into the sensor itself. To the best of our knowledge, sPomelo is the first fluorogenic aptamer of either chemistry to serve as a structural component of a sensing architecture, both as the strand displaced from an aptamer duplex and by DNAzyme cleavage, in addition to producing the readout.

## RESULTS

### Selection of Pomelo and identification of two compact reporter formats

To identify a D-FAP for TO1-biotin, we performed de novo SELEX^19,20^ using a random 50-nt DNA library (**Fig. 1A**). Before SELEX, a pilot assay using Lettuce^11^ showed that the binding capacity of the streptavidin-coated beads was approximately 3-3.2 nmol TO1-biotin per 100 µL of beads (**Supplementary Fig. S1**). However, when approximately 3 nmol TO1-biotin was conjugated to the beads, no DNA could be recovered from the first selection round. We hypothesized that the high surface density of TO1-biotin limited target accessibility. We therefore reduced the amount of immobilized TO1-biotin by 80% and occupied the remaining streptavidin-binding sites with free biotin^22^. This configuration was used for nine rounds of selection, with counterselection against biotin and the beads incorporated into Rounds 7-9 (**Supplementary Fig. S2B**).

The Round 9 selection pool was elongated by overlap-extension PCR (OE-PCR) and sequenced using nanopore sequencing^23^. Of 19,377 reads, 13,495 retained both intact primer regions and yielded 11,877 unique 50-nt sequences. The 361 sequences observed at least twice were clustered by pairwise Levenshtein distance using complete-linkage hierarchical clustering at a maximum intra-cluster distance of seven, yielding 251 clusters (**Supplementary Fig. S3**). Twenty-six candidates were selected for in-solution validation according to two criteria: (i) One to three of the most abundant sequences of each major multi-sequence cluster and (ii) four sequences that did not cluster with any other, selected for high read count (30-1, RPM = 1778.4, and 31-1, RPM = 1482. RPM, reads per million), or for lacking the G-rich motif common to the dominant clusters (37-1 and 46-1, **Supplementary Tables S1** and **S2**). All tested sequences activated TO1-biotin relative to a scrambled control and exhibited emission peaks ranging from 525 to 550 nm (**Supplementary Fig. S4**). Among these candidates, strand 5-1 produced the highest fluorescence signal in the initial screening (**Fig. 1B**). Additional sequences closely related to 5-1, including 5-2 and 5-3A, were subsequently tested, but 5-1 remained the brightest candidate (**Supplementary Fig. S5**). We therefore selected 5-1 for further investigation and termed it Pomelo.

To explore the functional core of Pomelo, we generated a series of truncations based on its mFold-predicted^24^ secondary structures (Pomelo-a to Pomelo-i; **Fig. 1C**). Fluorogenic activity was broadly retained across the truncation series. Even Pomelo-d, the dimmest construct, showed only a modest reduction (-7%) in fluorescence, whereas several truncated constructs matched or exceeded the fluorescence of full-length Pomelo (**Fig. 1D**). These results indicated that the determinants of TO1-biotin activation reside within a compact region of the original sequence.

Two truncation pathways produced reporter formats suited to different sensing mechanisms. Pomelo-i retained the fluorogenic core in a compact predicted fold. This fold contained a large G-rich loop and a smaller lower loop connected by a short stem. Removal of the accessory stem left an accessible site at which a recognition element could be introduced. Target-dependent organization of this region could therefore regulate formation of the fluorogenic fold. On this basis, we adopted Pomelo-i as a scaffold for split and structure-switching sensors (**Fig. 1E**).

A second compact reporter emerged while we probed Pomelo-c for potential splitting sites. We initially scanned cleavage sites across Pomelo-c in search of pairs of nonfluorescent fragments that would recover fluorescence upon reassembly. Instead, cleavage at one site yielded a 21-nt fragment, Pomelo-c4R, that retained nearly the full fluorescence of Pomelo-c in the absence of its complementary fragment. A neighboring 19-nt fragment, Pomelo-c5R, retained approximately 85% of the fluorescence of Pomelo-c at a 10:1 concentration ratio of the DNA and TO1-biotin (**Supplementary Fig. S6**). The relative fluorescence varied with the DNA-to-fluorogen ratio in subsequent experiments, reflecting differences in oligomeric assembly which will be discussed later. Thus, rather than functioning as one half of a split aptamer, Pomelo-c5R behaved as a self-sufficient minimal reporter. We termed this 19-nt reporter sPomelo (**Fig. 1F**).

Together, the truncation studies identified two compact reporter formats derived from Pomelo. Pomelo-i/TO1-biotin provides a scaffold in which target recognition can be directly coupled to fluorogenic folding, whereas sPomelo/TO1-biotin provides a short fluorogenic reporter that can be incorporated into intermolecular sensing architectures. We therefore investigated the molecular assembly and photophysical properties of sPomelo before evaluating the two reporter formats in complementary sensing strategies.

**Figure 1.**
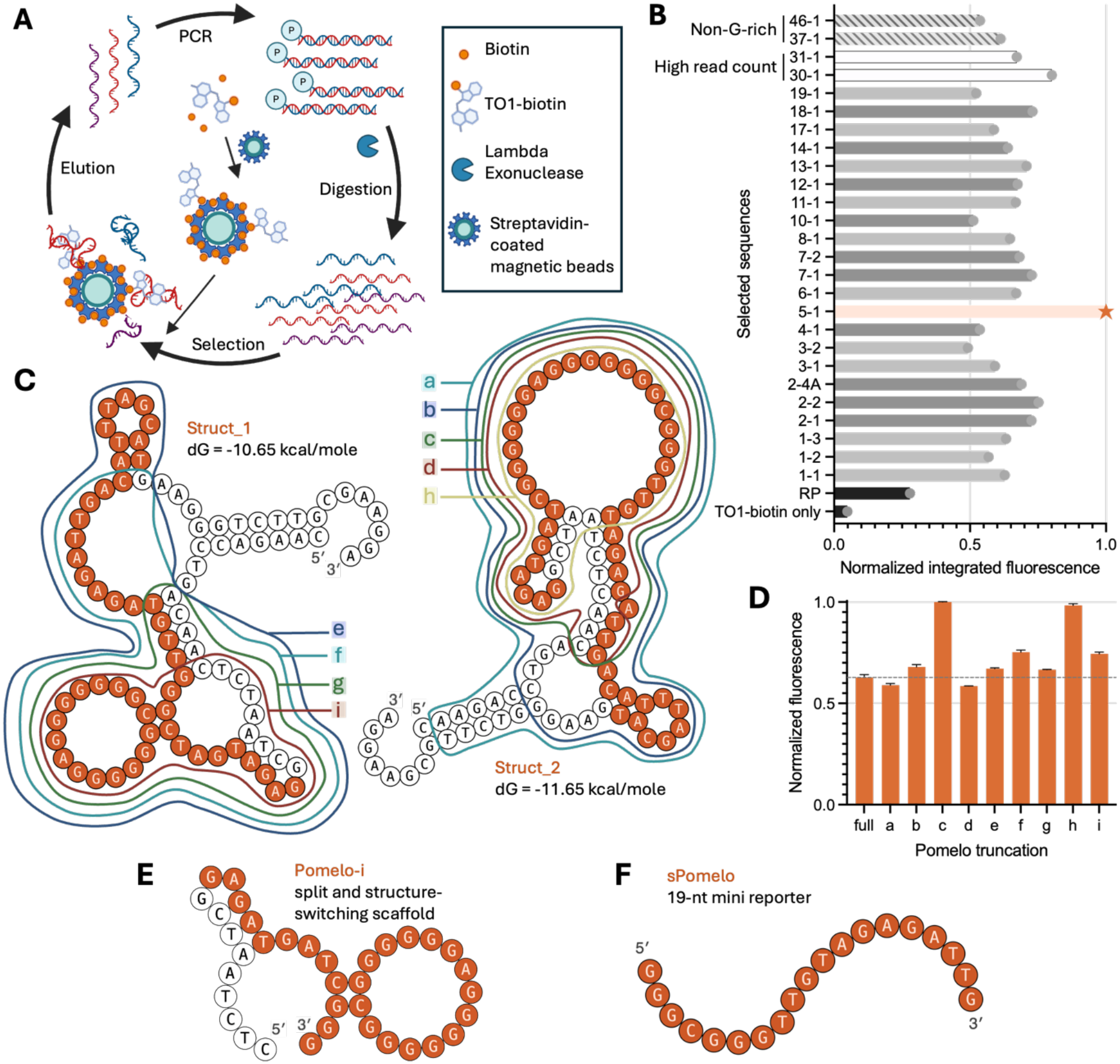
Generation of the Pomelo family. (**A**) The selection workflow (Round 1-6) for TO1-biotin-binding DNA aptamer identification (**Materials and Methods**), created with BioRender.com. Complete workflows of both positive and counterselection are shown in **Supplementary Fig. S2**. (**B**) The Round 9 SELEX pool was sequenced and clustered, yielding 26 candidates for subsequent in-solution validation. Among them, 5-1, the first sequence in Cluster 5, exhibited the strongest fluorescence. RP, reverse primer for the SELEX library, was used here as a control sequence. Raw fluorescence emission spectra are shown in **Supplementary Fig. S4**. (**C**) Truncation 5-1 (i.e., Pomelo). Both secondary structures were based on the same sequence, with the predicted delta G (ΔG) labeled next to the corresponding structures. Truncations were decided and performed based on these secondary structures. (**D**) In-solution test for the truncated strands shown in (**C**). The dashed line indicated the fluorescence intensity of the untruncated full-length Pomelo (full). (**E**)-(**F**) Secondary structures of Pomelo-i, the scaffold for subsequent split and structure-switching sensor design, and sPomelo, a 19-nt mini reporter, respectively. In (**C**), (**D**) and (**F**), white circles indicate the universal primer-binding regions incorporated into the SELEX library; secondary structures were predicted by mFold^24^ and subsequently rendered with AptaRender^25^.

### Tetrameric assembly and photophysical characterization of sPomelo

The 19-nt sPomelo sequence raised the question of whether such a short strand could form a complete TO1-biotin-binding pocket by itself. We therefore investigated the oligomeric state of sPomelo. Native gel electrophoresis revealed a slowly migrating sPomelo species consistent with the formation of a higher-order complex. Comparison with ss/ds DNA ladders suggested that the complex contained four sPomelo strands^26^. Complex formation was enhanced by K^+^ (**Fig. 2A**), consistent with the G-rich sequence of sPomelo and the possible presence of an intermolecular G-tetrad within the assembled structure^27,28^.

We next examined the K⁺ and Mg^2^⁺ dependence of sPomelo/TO1-biotin. Fluorescence increased by 20% between 0 and 2 mM K⁺ and subsequently reached a plateau over the remaining concentration range (**Fig. 2B**, top). Thus, K⁺ is required for efficient formation of the active complex, although the fluorescence remains relatively stable once a low concentration of K⁺ is present. This behavior is consistent with the K⁺-enhanced tetramer formation observed by native gel electrophoresis (**Fig. 2A**). Mg^2^⁺ induced a similar pattern over the tested concentration range (**Fig. 2B**, bottom), with fluorescence increasing by 18% between 0 and 2 mM Mg^2+^. We compared the ion dependence of sPomelo with those of other TO1-biotin-binding FAPs, including the DNA aptamers Lettuce and 02a^12^ and the RNA aptamer Mango II^6^. Corn/DFHO was included because it also forms a dimeric fluorogenic complex^29^, providing a relevant oligomeric RNA comparator. Lettuce and Mango II/TO1-biotin were highly dependent on both K^+^ and Mg^2+^, whereas 02a/TO1-biotin’s fluorescence was enhanced by K^+^ but suppressed by Mg^2+^, within the tested range. In contrast, Pomelo/TO1-biotin and Corn/DFHO remained insensitive to both metal ions (**Fig. 2C**). These results suggest that FAP/dye complexes exhibit distinct binding modes in which metal ions play different roles. Pomelo’s metal-ion independence indicates that K^+^ and Mg^2+^ primarily stabilize the oligomeric structure of sPomelo rather than directly promote formation of the sPomelo/TO1-biotin complex. Moreover, the distinct ion-dependence profiles of sPomelo/TO1-biotin and Corn/DFHO suggest different underlying binding mechanisms, despite both forming multimeric dye-bound complexes^30^.

We then characterized the binding and photophysical properties of sPomelo/TO1-biotin. Its apparent dissociation constant (k_d_^app^) was determined to be 7.1 µM in the SELEX buffer, which is weaker than that of most FAPs including Pomelo/TO1-biotin^6,12,17^ (**Fig. 2D**, top; **Supplementary Table S3**). However, because formation of the fluorescent complex involves multiple sPomelo strands, this value represents the apparent concentration-dependent formation of the active complex rather than a simple 1:1 binding equilibrium. The sPomelo/TO1-biotin complex exhibited a quantum yield of 0.72, higher than those of most FAPs including Pomelo and 02a in complex with TO1-biotin^6,17^ (0.46 and 0.67, respectively; **Fig. 2D**, bottom and **Supplementary Table S3**). Its excitation and emission maxima at 505 and 525 nm, respectively, were slightly blue-shifted compared to those of 02a (Ex: 510 nm, Em: 545 nm) and Mango II (Ex: 510 nm, Em: 530 nm), whereas Lettuce/TO1-biotin showed a comparatively red-shifted relative profile relative to all other pairs (Ex: 525 nm, Em: 560 nm, **Supplementary Fig. S7**). In contrast, Lettuce in complex with its original fluorogen DFHBI-1T was blue-shifted relative to sPomelo/TO1-biotin (Ex: 455 nm, Em: 505 nm)^11^. sPomelo/TO1-biotin therefore exhibited a color different from those of the other D-FAP/fluorogen pairs.

The spectral differences among the FAP/dye complexes were also apparent by direct visualization. We photographed the FAP panel after incubation with TO1-biotin, DFHO, or DFHBI-1T under UV (302 nm) excitation (**Fig. 2E**). Lettuce/TO1-biotin exhibited a distinct yellowish fluorescence color, while Lettuce/DFHBI-1T displayed a more greenish color, consistent with its red-shifted excitation-emission profile in complex with TO1-biotin and its blue-shifted profile in complex with DFHBI-1T. The panel also showed that Lettuce activated both TO1-biotin and DFHBI-1T, whereas Pomelo, sPomelo and 02a showed detectable activation primarily with TO1-biotin. Weak TO1-biotin fluorescence was observed with the noncognate FAP Corn^31^, which was also reported to show nonspecific turn-on signals binding another dye, thioflavin T^32^ due to its G-quadruplexes, but the signal was substantially lower than the corresponding cognate FAP/dye signals. The visual comparison therefore supported the preferential activation of TO1-biotin by Pomelo and sPomelo while also revealing low-level non-specific activation by some structured aptamers. Pomelo’s selectivity for TO1-biotin over DFHBI-1T was also quantitatively demonstrated, in comparison with Lettuce (**Supplementary Fig. S8**).

Finally, we compared the photostability^11^ of Pomelo/TO1-biotin with that of the RNA-based Mango II/TO1-biotin complex. After 20 s of exposure to the excitation light source, Pomelo/TO1-biotin retained approximately 60% of its initial fluorescence, whereas Mango II/TO1-biotin retained approximately 30% (**Supplementary Fig. S9A**). The fluorescence intensities subsequently remained relatively stable over the remaining measurement period. Pomelo/TO1-biotin therefore showed greater resistance to photobleaching than Mango II/TO1-biotin under the illumination condition tested. Beyond photostability, we also evaluated fluorescence stability in serum and across a range of pH values, under which Pomelo/TO1-biotin performed comparably to Mango II/TO1-biotin (**Supplementary Fig. S9B, C**).

Together, these results indicate that sPomelo forms a compact tetrameric complex that selectively activates TO1-biotin. Although low K^+^ promotes active-complex formation, fluorescence then remains stable across the tested working range. Its compact size and photophysical properties therefore support its use as a fluorogenic reporter in modular sensing architectures.

**Figure 2.**
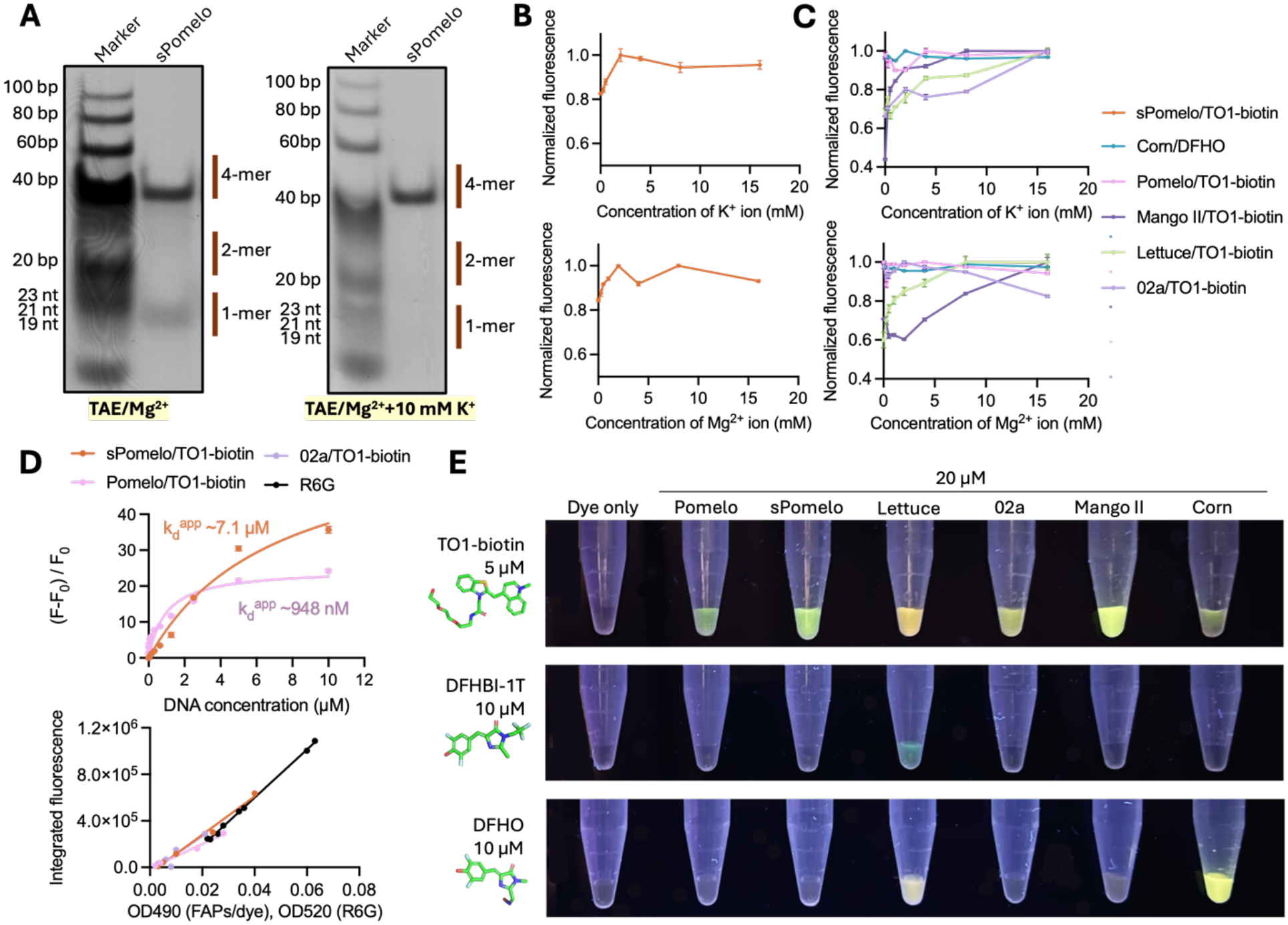
Characterization of sPomelo/TO1-biotin and comparison with other FAP/dye complexes. (**A**) Native 10% polyacrylamide gel electrophoresis showed that sPomelo formed tetramers in the presence of Mg^2+^ alone and Mg^2+^/K^+^, with the latter condition promoting more complete tetramerization, as indicated by the disappearance of the monomer band. Uncropped images are shown in **Supplementary Fig. S10**. Gel electrophoresis was performed at 4°C. (**B**) K^+^ and Mg^2+^ dependency analysis for sPomelo/TO1-biotin. Each concentration has 3 replicates. (**C**) K^+^ and Mg^2+^ dependency analyses for Corn/DFHO, Pomelo/TO1-biotin, Mango II/TO1-biotin, Lettuce/TO1-biotin and 02a/TO1-biotin. Each concentration has 3 replicates. The legend applies to both panels **B** and **C**. (**D**) Characterization of multiple D-FAP/TO1-biotin complexes. Top: fitted apparent dissociation constants (k_d_^app^) for sPomelo/TO1-biotin and Pomelo/TO1-biotin. Each concentration has 3 replicates. Bottom: relative quantum yield plots of sPomelo/TO1-biotin, Pomelo/TO1-biotin and 02a/TO1-biotin, using R6G as the reference standard. Absorbance values were corrected subtracting the buffer background. Calculated quantum yield values are provided in **Supplementary Table S3**. (**E**) Photograph under UV illumination of a panel of FAPs and three dyes. Samples were illuminated using a UVM-57 handheld UV lamp (6 W, 302 nm). Each 1.5 mL UV-clear tube contained 200 µL of the indicated complex in SELEX buffer supplemented with 100 mM KCl. The photo was cropped and processed to remove visible debris and light reflections. The unprocessed image is shown in **Supplementary Fig. S11**. Error bars represent standard deviations. TAE, Tris-Acetate-EDTA; R6G, Rhodamine 6G.

### Pomelo-i sensing architectures

Following the “split Lettuce” system by the Jaffrey Group^11^, we sought to develop a “split Pomelo” to sense ssDNA and RNA. Here, Pomelo was split into two nonfluorescent DNA fragments^33^, each containing flanking sequences complementary to adjacent regions of the target ssDNA or RNA. Target binding brings the two fragments together, allowing them to reconstitute the functional Pomelo (**Fig. 3A**). Similar to the three-way-junction (3WJ)^34^ design of “split Lettuce”, we applied a 1-base-pair (bp) linker and a 1-nt unpaired bulge between the fluorogenic pocket and the flanking sequences.

We started from the metastable Pomelo-i to reduce the background signal. Pomelo-i was further minimized by removing the bulge to give Pomelo-iT. We assigned two splitting sites which were expected to disrupt the G-rich region, resulting in constructs Pomelo-iTa and -iTb (**Fig. 3B**). As a proof of concept, we tested both constructs with 1 µM SARS-CoV-2 cDNA fragment. Construct a exhibited a 1.9-fold increase in fluorescence upon the addition of the cDNA fragment, while construct b led to a 1.6-fold response (**Fig. 3C**). Thus, construct a was selected for further validation.

Further, we investigated the dose responses of construct a for both ssDNA (SARS-CoV-2 cDNA fragment) and RNA (the corresponding viral RNA fragment). The cDNAs gave a linear response with a limit of detection (LOD, determined by 3σ/slope) of 32.1 nM. The viral RNA curve was fitted with a four-parameter logistic (4PL) model with an LOD of 9.3 nM (**Fig. 3D-F**). Together, these results demonstrated that Pomelo could serve as a fluorogenic and signal transducing module to detect both ssDNA and RNA. Notably, compared to “split Lettuce”, which comprises 32-nt and 14-nt fragments (excluding the flanking sequences), both “split Pomelo” fragments are only 16 nt long. This smaller size allows higher flexibility for flanking-sequence design.

In addition to the “split Pomelo” architecture, we also developed another one based on the structure switching strategy, which has been widely demonstrated with R-FAPs such as Pepper^35^, Spinach^36^ and Broccoli^37^, for small-molecule sensing, in combination with small molecule aptamers. We replaced the 5-bp stem with a ligand-binding pocket to enable the structure-switching based signal transduction. By turning the bulge in Pomelo-i into a 3-bp stem, we linearized the whole structure while maintaining the functional scaffold. The G-rich L-argininamide (L-arm)-binding DNA aptamer 12-79^38^ was selected to be integrated into the Pomelo-i-based fluorogenic pocket (**Fig. 3G**). This aptamer is known to exert a ‘zippering-up’ effect on its stem upon ligand binding. Although the aptamer was originally selected using arginine, subsequent studies showed more applications for the recognition and sensing of L-arm, a widely used chemical analog of naturally occurring the metabolite arginine^39,40^. The other aptamer identified through the same SELEX, 12-28, has been proven to exhibit much stronger affinity for L-arm compared to arginine^38^.

We optimized the transducer length^41–43^ of the sensor and moved forward with the 4-bp transducer (**Fig. 3H**). Interestingly, this design produced a turn-off, rather than the intended turn-on, response upon L-arm addition (**Fig. 3K**). We further generated the sensor’s concentration-response curves for L-arm, which were fitted with separate 4PL models (**Fig. 3I**). The sensor showed an estimated LOD of 26 µM for L-arm. This Pomelo-i-based L-arm sensor showed little response to other structurally similar compounds including alanine, arginine and glutamine (**Fig. 3J**).

In the development of the nucleic-acid sensor, we truncated the whole bulge and designed a minimized scaffold Pomelo-iTa (**Fig. 3B**). We also found Pomelo-iTa-based sensors could respond to L-arm with similar patterns as Pomelo-i-based ones, but with lower sensitivities (**Supplementary Fig. S12**). Together, these results show that Pomelo-i can support ligand-responsive structure switching, although the direction of the response had to be determined empirically (see Discussion).

**Figure 3.**
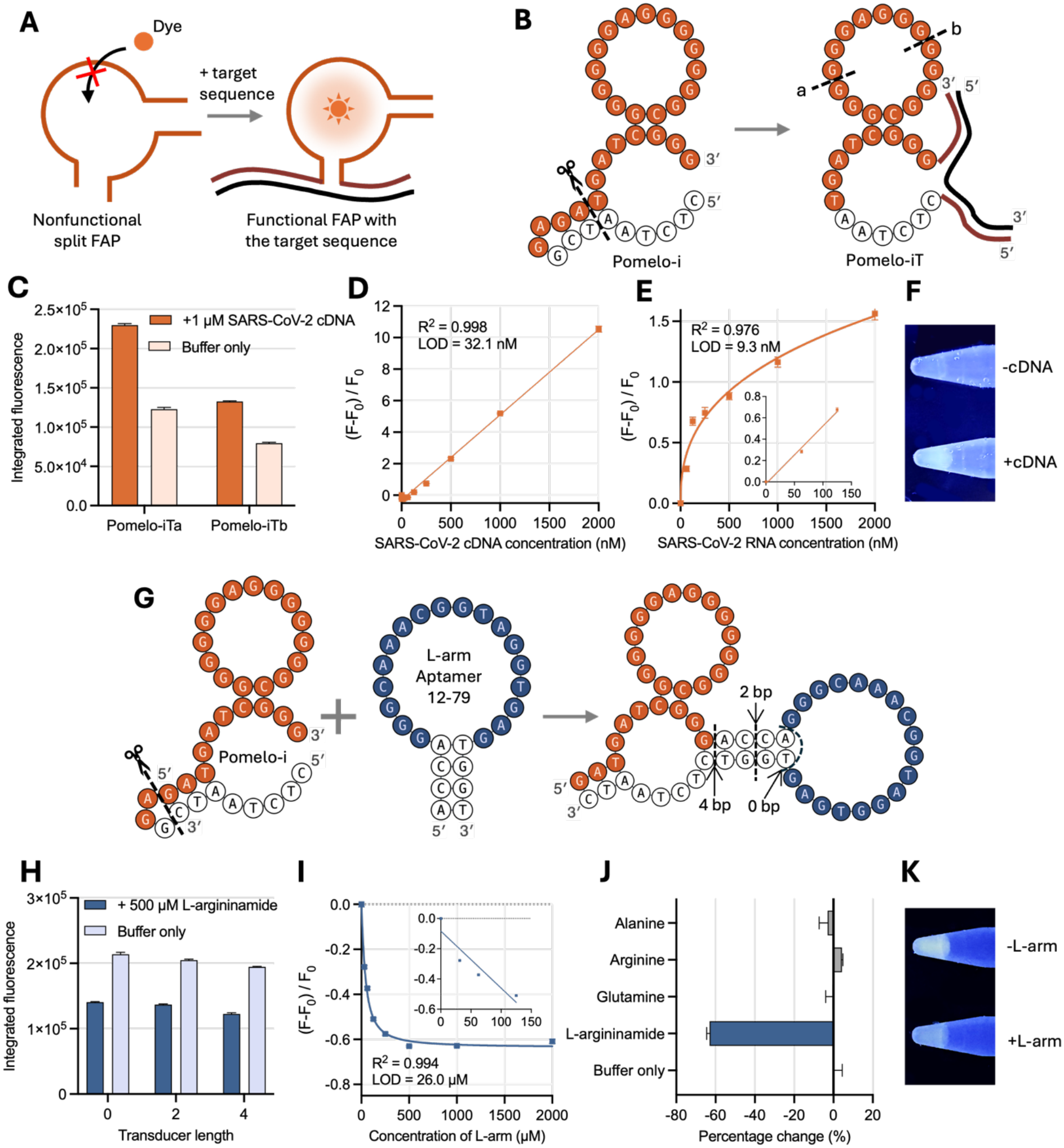
Development, optimization, and characterization of Pomelo-i-based biosensors. (**A**) Schematic of the split-FAP strategy for nucleic acid sensing. The target sequence brings two non-functional FAP fragments together to form a functional one, thereby activating the fluorogen and generating fluorescence. (**B**) 36-nt Pomelo-i was shortened to 29-nt Pomelo-iT and subsequently adapted to the split-FAP scaffold. The two designed splitting sites, a and b, are indicated. (**C**) Splitting sites a and b shown in panel **B** were tested in the presence and absence of the target sequence. Splitting site a was selected for subsequent characterization because it produced a greater fluorescence difference. (**D**) Calibration curve for SARS-CoV-2 cDNA detection. Responses were fitted using a linear model. (**E**) Calibration curve for SARS-CoV-2 RNA detection. Responses were fitted using a four-parameter logistic (4PL) model. The low-concentration range (0-125 nM) was fitted using a linear model for limit of detection (LOD) estimation. (**F**) Direct visualization of the nucleic-acid sensor under UV. The unprocessed image is provided in **Supplementary Fig. S13A**. (**G**) Schematic of structure-switching strategy for small molecule sensing, illustrated using an L-arm sensor comprising Pomelo-i and the L-arm 12-79 DNA aptamer. Bases in 12-79’s loop are highlighted in blue. (**H**) Transducer length was optimized to 4 bp because it produced the largest relative fluorescence difference. The tested transducers are shown in panel **G**. (**I**) Calibration curve for L-arm detection. Responses were fitted using a 4PL model. The low-concentration range (0-125 µM) was fitted using a linear model for LOD estimation. (**J**) Selectivity of the L-arm sensor against alanine, arginine and glutamine. (**K**) Direct visualization of the L-arm sensor under UV. The unprocessed image is provided in **Supplementary Fig. S13B**. All data were obtained from 3 replicates at each condition/concentration. Error bars represent standard deviations. DNA secondary structures shown in panels **B** and **G** were predicted by mFold^24^ and plotted with AptaRender^25^. LOD, limit of detection; L-arm, L-argininamide.

### sPomelo as a label-free strand-displacement reporter

FRET-based strand-displacement aptasensors are a widely used approach to turn a DNA aptamer into an optical biosensor^44,45^. However, DNA modifications substantially increased the costs (**Supplementary Table S4**), especially in the fine-tuning stage. Therefore, we explored Pomelo’s potential to serve as an alternative label-free fluorogenic readout for the strand-displacement aptasensors.

In a classical FRET-based design, a fluorescently labeled aptamer was initially quenched by a quencher-modified cDNA strand, while the target displaces the cDNA and recovers the fluorescence. We here sought to replace the 10-20-nt^46,47^ cDNA strand with the 19-nt sPomelo to dispense with any labeling (**Fig. 4A**). In our previous report^48^, we constructed a FRET-based SARS-CoV-2 spike protein strand-displacement fluorescent aptasensor with its aptamer Apt2^49^ (**Fig. 4B**). Here we investigated whether sPomelo can be an alternative in this design. Our previous report revealed that the lower stem and the tails of Apt2 are highly flexible and could tolerate mutations^48^. Thus, we redesigned these bases to facilitate the partial hybridization with sPomelo (**Fig. 4C**). As a result, the sPomelo-based strand-displacement fluorescence aptasensor exhibited enhanced fluorescence intensities as the spike protein concentration increased (**Fig. 4D**). Notably, compared to the previously reported FRET-based one, the sPomelo-based sensor has a narrower working range with an estimated LOD of 4.3 nM, which is lower than the previously reported 5.5 nM. The sensor exhibited high selectivity against BSA and lysozyme (**Fig. 4E**).

To demonstrate the generalizability of the sPomelo-based strand-displacement fluorescence aptasensor, we redesigned the tails of the glucose aptamer^50^ to enable partial hybridization^51,52^ with sPomelo (**Fig. 4F**). The ratio between sPomelo and the glucose aptamer was first optimized by measuring the fluorescence responses to 50 mM glucose and an equal volume of pure water, from which a ratio of 2:1 was selected for its greatest fluorescence difference (**Supplementary Fig. S14**). The glucose sensor resulted in an estimated LOD of 4.0 mM (**Fig. 4G, J**). Specificity was demonstrated by scrambling the glucose-binding pocket, which disrupted the signal (**Fig. 4H**). Other FAP/dye systems, such as 46-nt Lettuce/TO1-biotin^17^ and 28-nt Corn/DFHO^31^, were both too long to support the same function (**Fig. 4I** and **Supplementary Fig. S15**), highlighting the suitability of the sPomelo-based system for this application. Together, sPomelo has proven to be a promising and generalizable scaffold for label-free strand-displacement aptasensors, as an alternative to the traditional FRET-based ones. Moreover, beyond nucleic acids and small molecules, we here demonstrated sPomelo’s application in protein detection.

**Figure 4.**
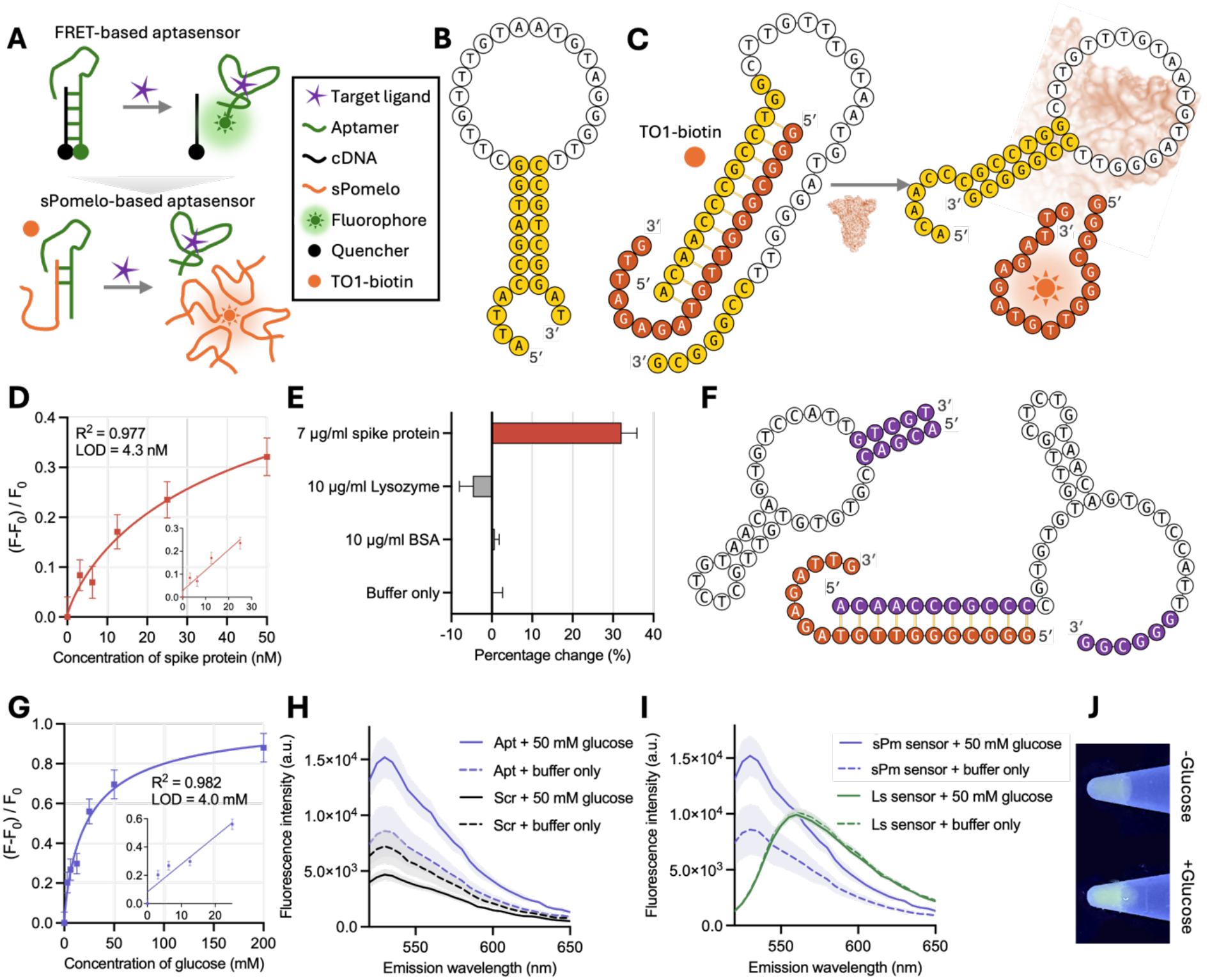
Development and characterization of sPomelo-based strand-displacement aptasensors. (**A**) Schematic of the traditional FRET-based (top) and label-free sPomelo-based (bottom) strand-displacement sensing strategies. The target ligand displaces the complementary DNA (cDNA) strand from the aptamer, thereby restoring or generating fluorescence. (**B**) Secondary structure of the DNA aptamer for SARS-CoV-2 spike protein, termed Apt2, which was subsequently used to design the sensor. Bases in the stem and tail are highlighted in yellow. (**C**) Schematic of the label-free sPomelo-based strand-displacement aptasensor for detecting SARS-CoV-2 spike protein using Apt2. The lower stem and tail of Apt2 were redesigned to complement the sPomelo sequence. (**D**) Calibration curve for SARS-CoV-2 spike protein detection. Responses were fitted using a 4PL model. The low-concentration range (0-25 nM) was fitted using a linear model for LOD estimation. (**E**) Selectivity of the SARS-CoV-2 spike protein sensor against lysozyme and bovine serum albumin (BSA). (**F**) Design of the sPomelo-based strand-displacement sensor for glucose. Left: the secondary structure of the glucose aptamer. Bases in the stem and tail are highlighted in purple. Right: redesign of the glucose aptamer to complement the sPomelo sequence. (**G**) Calibration curve for glucose detection. Responses were fitted using a 4PL model. The low-concentration range (0-25 mM) was fitted using a linear model for LOD estimation. (**H**) Scrambling the loop section of the glucose aptamer abolished the sensor response to glucose. (**I**) Replacing sPomelo with Lettuce and redesigning the binding arm accordingly did not produce a functional glucose sensor, indicating that the sensor architecture is specifically compatible with sPomelo. (**J**) Direct visualization of the sPomelo-based glucose sensor under UV. The unprocessed image is provided in **Supplementary Fig. S13C**. Protein sensor data were obtained from 2 replicates at each condition/concentration, while those of the glucose sensor were obtained from 3 replicates. Error bars and shaded areas represent standard deviations. DNA secondary structures shown in panels **B, C,** and **F** were predicted by mFold^24^ and plotted with AptaRender^25^. BSA, bovine serum albumin; Apt, (glucose) aptamer; Scr, scrambled (glucose) aptamer; sPm, sPomelo; Ls, Lettuce.

### Extension of sPomelo reporting to DNAzyme sensing

We next investigated whether sPomelo could also serve as a fluorogenic readout for a metal-ion-responsive DNAzyme. We selected a Li⁺-dependent DNAzyme 20-4^53^, which was previously engineered as a FRET-based sensor containing dye- and quencher-modified strands^53,54^ (**Fig. 5A**, top). In the sPomelo-based design, Li⁺-dependent cleavage of the substrate strand releases sPomelo, allowing sPomelo to form its fluorescent complex with TO1-biotin (**Fig. 5A**, bottom). This design replaces the dual-labeled FRET probe with an unmodified DNA reporter and a freely added fluorogen.

We first confirmed that Li⁺ did not directly affect the fluorescence of the sPomelo/TO1-biotin complex (**Supplementary Fig. S16**), providing a basis for the subsequent Li^+^ sensor design. The hybridization-region length was optimized by measuring TO1-biotin fluorescence in the presence and absence of 100 mM Li⁺ (**Fig. 5B**). A length of 6 nt produced the largest difference between the Li⁺-treated and untreated conditions and was selected for further experiments. We then varied the ratio of enzyme strand to substrate strand. A ratio of 1.5 provided the greatest signal-to-background ratio and was used in the subsequent assays (**Supplementary Fig. S17**).

Under the optimized conditions, the sPomelo-DNAzyme sensor exhibited a concentration-dependent fluorescence response to Li⁺ (**Fig. 5C, E**). The response was fitted using a linear model, resulting in an estimated LOD of 27.8 mM. Compared to the previously reported FRET-based one (LOD ∼2.2 mM)^53^, our sensor traded sensitivity for lower cost. To evaluate its selectivity, we tested the sensor against K^+^, Na^+^, NH_4_^+^, Mg^2+^ and Ca^2+^; Li⁺ produced the largest fluorescence response, although K^+^ and Mg^2+^ still produced non-negligible crosstalk (**Fig. 5D**). This will be further explained in the **Discussion**.

Together, these results extend sPomelo reporting from aptamer-mediated strand displacement to catalytic DNA sensing, while at the same time highlighting the need for further optimization to improve both sensitivity and ion selectivity. The successful coupling of sPomelo to both aptamers and a DNAzyme supports its use as a compact fluorogenic reporter across distinct nucleic-acid sensing mechanisms.

**Figure 5.**
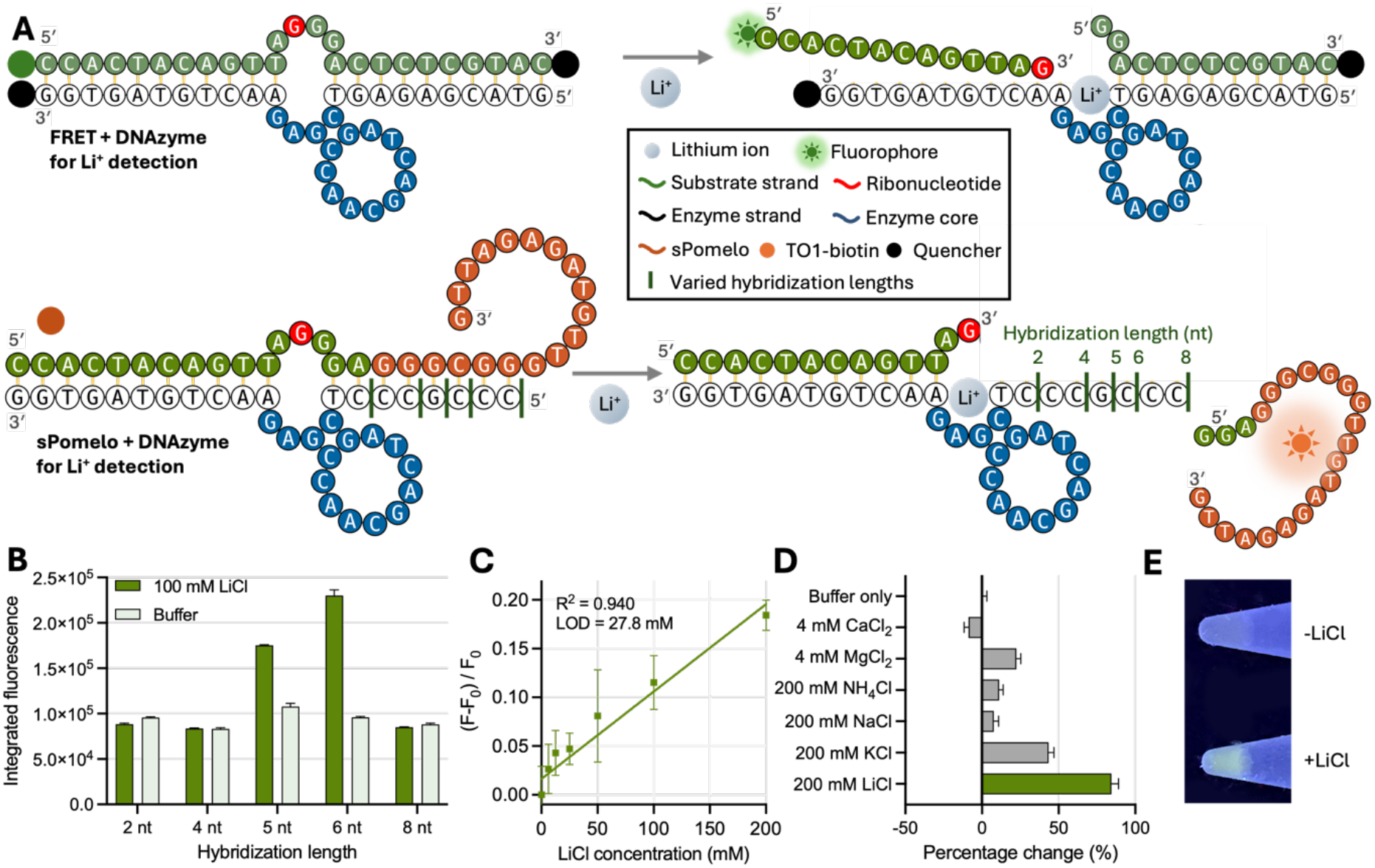
Development and characterization of sPomelo-DNAzyme sensor for lithium detection. (**A**) Schematic of the traditional FRET-based (top) and label-free sPomelo-based (bottom) DNAzyme ion-sensing strategies, illustrated with the lithium-activated DNAzyme 20-4. Lithium ions activate the DNAzyme, which cleaves the substrate strand at rG and subsequently releases the dye-labeled strand or sPomelo, thereby restoring or generating fluorescence. (**B**) Optimization of the hybridization length of the sPomelo-DNAzyme sensor for lithium detection. The tested hybridization lengths are shown in panel **A**, bottom. (**C**) Calibration curve for Li^+^ detection. Responses were fitted using a linear model. (**D**) Selectivity of the sPomelo-DNAzyme sensor for Li^+^ against Ca^2+^, Mg^2+^, NH_4_^+^, Na^+^, and K^+^. (**E**) Direct visualization of the sPomelo-DNAzyme sensor for lithium detection under UV. The unprocessed image is provided in **Supplementary Fig. S13D**. All data were obtained from 3 replicates. Error bars represent standard deviations. DNA secondary structures were plotted based on the originally reported structure of the 20-4 DNAzyme^53^.

### Structural modeling and optimization of sPomelo

To explore the molecular organization of the sPomelo tetramer, we used AlphaFold 3^21^ to predict a complex containing tetrameric sPomelo and TO1-biotin (**Fig. 6A** and **Supplementary Fig. S18**). The predicted DNA scaffold formed a compact G-rich assembly containing an intermolecular G-tetrad. This organization was consistent with the tetrameric state indicated by native gel electrophoresis, as well as the enhancement of complex formation by K⁺. The model therefore provides a plausible structural representation^55^ of the tetrameric sPomelo scaffold. The TO1 moiety is sandwiched between two planes formed by G3, G7 and T8 from two sPomelo units, where the G3 and G7 bases form a G-tetrad^27,28^ (**Fig. 6B**). The two aromatic rings of TO1 are nearly coplanar (interplanar angle = 1.31°; plane offset = 0.04 Å; **Fig. 6B** and **Materials and Methods**). These observations suggest that stacking within the intermolecular G-tetrad stabilizes TO1-biotin and restricts twisting between its aromatic rings, thereby enhancing fluorescence. This mechanism is consistent with that of typical twisted intramolecular charge-transfer (TICT) fluorophores^56,57^.

In parallel, we performed a partial single-nucleotide mutational scan to identify sequence positions that affect the fluorescence of sPomelo in complex with TO1-biotin, within a selected subset of variants (**Fig. 6C**). Substitutions were distributed across the 19-nt sequence, including positions within its G-rich regions and the intervening nucleotides. The variants produced a broad range of fluorescence responses. The G3T, G7T, T8A, and T9A substitutions reduced fluorescence relative to the original sPomelo, with G3T producing the greatest reduction, indicating that these positions contribute to the formation or function of the fluorescent complex. These results are consistent with the AlphaFold 3 (AF3)-predicted structure, in which G3, G7, and T8 surround the TO1 moiety and provide direct stacking interactions that promote fluorophore activation. In contrast, G15T and A16T increased fluorescence, and A12T produced the highest fluorescence of the panel (**Fig. 6C**).

Among the tested variants, sPomelo-A12T produced approximately 1.9-fold higher fluorescence than the original sPomelo. We further tested double and triple mutants combining A12T with G15T and A16T to determine whether their fluorescence-enhancing effects were additive (**Fig. 6D**). However, none of the combined variants exceeded the fluorescence of the A12T single mutant. We therefore identified sPomelo-A12T as the brightest variant in the tested panel.

Together, the structural model and mutational analysis provide complementary information about sPomelo. The tetramer prediction offers a model for the organization of the DNA scaffold, and the stacking position of TO1-biotin was further demonstrated by independent sequence engineering. The empirical mutational scanning also yielded several brighter variants, including the A12T variant, which turned out to be the brightest. Further structural studies will be required to explain how A12T outperforms the original sPomelo.

**Figure 6.**
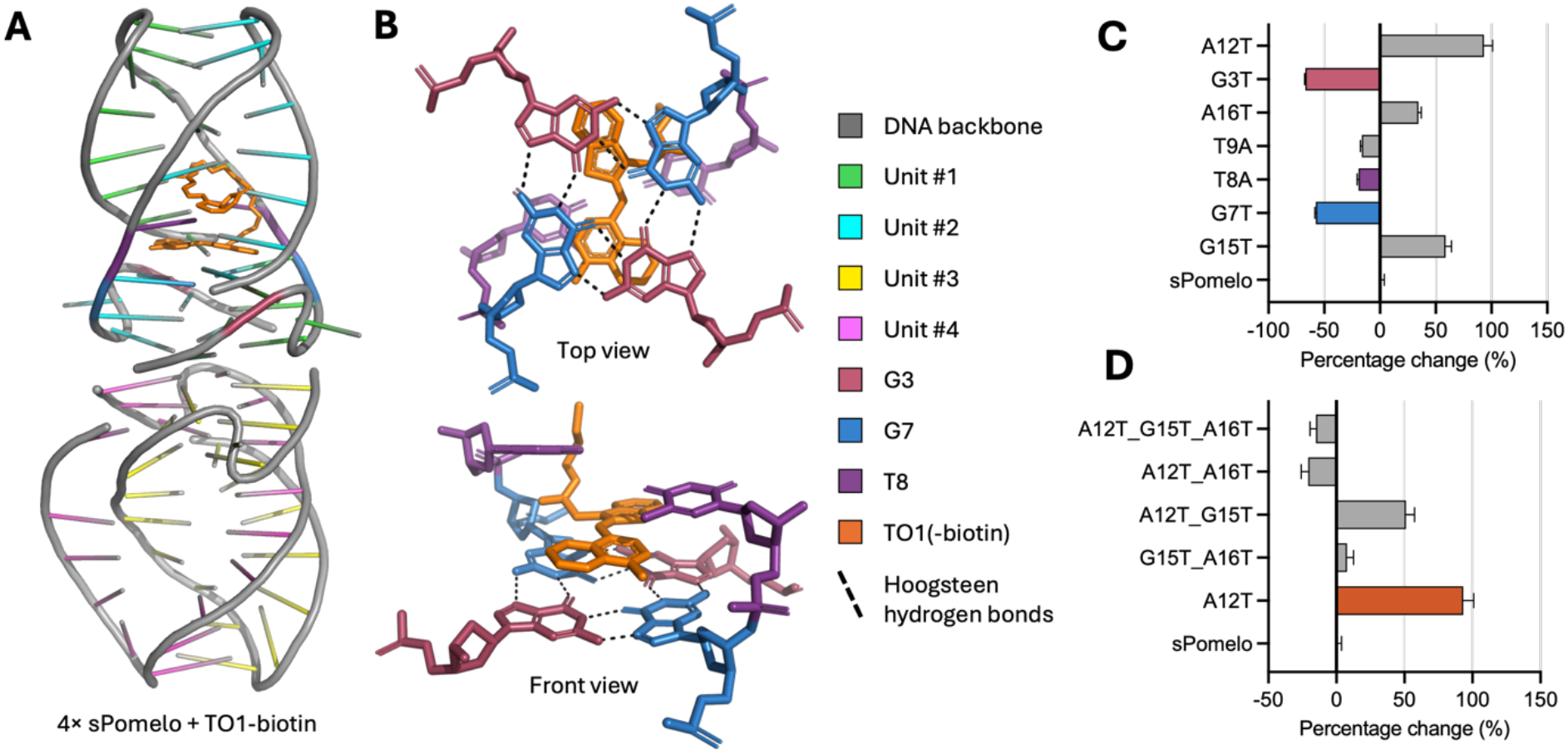
Structural modeling and optimization of sPomelo/TO1-biotin in the tetramer state. (**A**) The tertiary structure of the tetrameric sPomelo/TO1-biotin complex was predicted using AlphaFold 3 (AF3). Five models were generated and the model with the highest ranking score (0.332) was retained for subsequent analysis. Confidence metrics and other predicted models are shown in **Supplementary Fig. S18**. Four sPomelo units were color-coded in green, cyan, yellow and pink, respectively. TO1-biotin, highlighted in orange, is positioned between unit #1 and #2. G3, G7 and T8 bases are highlighted in dusty rose, blue and purple, respectively. (**B**) Relative positions of the TO1 moiety of TO1-biotin (the PEG linker and biotin moiety are truncated for a clearer representation), G3, G7, and T8 bases, as predicted by the AF3 model shown in panel **A**. G3 and G7 bases are predicted to form a G-tetrad with the predicted Hoogsteen hydrogen bonds indicated by black dotted lines. The legend applies to both panels **A** and **B**. (**C**) In-solution analysis of a selected subset of sPomelo mutants. The G3T and G7T mutants disrupted the predicted G-tetrad that supports TO1-biotin binding, thereby significantly reducing fluorescence. (**D**) In-solution analysis of double and triple mutants containing A12T, G15T and A16T substitutions. The combined mutations produced limited additive effects, and A12T remained the variant with the largest fluorescence enhancement among the tested strands. DNA tertiary structures in panels **A** and **B** were visualized using PyMOL^58^. All data in panels **C** and **D** were obtained from 3 replicates. Error bars represent standard deviations.

## DISCUSSION

Pomelo addresses three limitations of existing D-FAPs through two complementary formats derived from a single selected sequence. 36-nt Pomelo-i provides a scaffold for coupling target recognition to fluorogenic folding, whereas the 19-nt sPomelo provides a short reporter strand that can be incorporated into strand-displacement and DNAzyme-based sensing architectures. For color, the excitation and emission maxima of sPomelo/TO1-biotin (505 and 525 nm) are blue-shifted by 5 and 20 nm from those of 02a (510 and 545 nm) and by 20 and 35 nm from those of Lettuce (525 and 560 nm) (Supplementary Fig. S7). Lettuce with its original fluorogen DFHBI-1T (455 and 505 nm)^11^ lies 50 and 20 nm to the blue of sPomelo/TO1-biotin (**Fig. 2E**). The sPomelo complex therefore differs in color from the other D-FAP pairs, although the shift from 02a is modest and length is the larger advantage. For length, sPomelo is substantially shorter than Lettuce (46 nt)^11^, 02a (54 nt)^12^, and the dimethylindole red and dapoxyl aptamers (both 42 nt)^9,10^, yet its complex with TO1-biotin has a quantum yield of 0.72, compared with 0.46 for Pomelo and 0.67 for 02a under identical conditions (**Fig. 2D**, bottom and **Supplementary Table S3**). These results show that reducing reporter length need not compromise the fluorescence efficiency of the assembled complex, and the short strand permits integration into sensing designs in which the reporter must also function as a hybridizing and releasable component.

The fluorogenic activity retained by sPomelo appears to depend on intermolecular assembly. Native PAGE resolved a slowly migrating species consistent with a tetramer, and the disappearance of the monomer band upon K⁺ addition supported more complete assembly under these conditions (**Fig. 2A**). The subsequent AF3 model suggests how multiple short strands could jointly construct a fluorogen-binding pocket: the TO1 moiety lies between base planes contributed by two sPomelo units, with G3 and G7 participating in an intermolecular G-tetrad (**Fig. 6B**). The nearly coplanar arrangement of the two aromatic rings in the predicted complex is consistent with fluorescence enhancement through restriction of inter-ring motion^59,60^. A related strategy of constructing a binding pocket across subunits occurs in Corn, which sandwiches DFHO at the interface of a homodimer^7,61^. Intermolecular assembly may therefore provide a route to compact fluorogenic strands by distributing the structural requirements for dye binding across multiple copies.

This structural interpretation remains provisional. Substitutions at the predicted TO1-proximal positions reduced fluorescence, supporting their functional importance without establishing their specific contacts with the dye (**Fig. 6C**). Fluorescence intensity reflects folding, oligomerization, fluorogen binding, and the photophysics of the bound fluorogen; mutation-induced changes cannot distinguish these contributions on their own. The AF3 model consequently serves as a source of testable hypotheses rather than a validated complex structure. The empirically identified sPomelo-A12T variant illustrates both the opportunity for further optimization and the limits of the current model. It produced approximately 1.9-fold higher fluorescence than sPomelo, but combining A12T with G15T and A16T provided no additional improvement (**Fig. 6D**). Further experimental structure determination will be needed to explain these effects and guide engineering. Our previous sequencing-chip platform enabled high-throughput optimization of Lettuce without prior structural information^17,18^, suggesting a complementary route for exploring the sequence space of sPomelo beyond model-guided substitutions.

Intermolecular assembly also introduces a concentration requirement. The apparent dissociation constant of 7.1 µM obtained for sPomelo/TO1-biotin reflects a system in which oligomerization and fluorogen binding may be coupled and should not be interpreted as a simple 1:1 binding constant. Comparison with the apparent value of 948 nM for Pomelo/TO1-biotin must therefore account for their potentially different assembly mechanisms. sPomelo was functional at the micromolar strand concentrations used here, but its performance at lower concentrations may be limited by formation of the active oligomer. The compact 19-nt format thus offers an advantage for sensor integration, but its concentration-dependent assembly must be considered when selecting assay conditions.

The ionic response of sPomelo/TO1-biotin addresses the third limitation, ionic dependence, within the tested conditions. Fluorescence increased by approximately 20% between 0 and 2 mM K^+^ and by 18% between 0 and 2 mM Mg^2+^, then remained relatively stable up to at least 16 mM K^+^ and Mg^2+^ (**Fig. 2B**). In comparison, Lettuce/TO1-biotin and Mango II/TO1-biotin varied across the same titrations, while 02a/TO1-biotin showed distinct responses to K^+^ and Mg^2+^ (**Fig. 2C**). Together with the PAGE results, these observations are consistent with a role for cations in stabilizing the active assembly, although they do not exclude effects on fluorogen binding. The plateau in fluorescence provides flexibility to adjust buffer composition for the recognition element. This behavior is particularly useful when coupling the reporter to an ion-responsive recognition element, provided that reporter-derived interference is evaluated under the final sensing conditions.

A related limitation is the potential for TO1-biotin to interact with noncognate G-quadruplex structures. The thiazole-orange scaffold is known to associate with nucleic acids, including G-quadruplexes, and such interactions can restrict fluorophore rotation and increase fluorescence^62^. This raises a concern because both sPomelo and its predicted TO1-binding environment contain G-quadruplex features. Nevertheless, TO1-biotin has been used extensively with the Mango family for RNA imaging^5,63,64^ and sensor construction^65,66^, which demonstrates its practical utility, while emphasizing the need for appropriate sequence and noncognate-structure controls when Pomelo is applied in complex samples.

Pomelo-i accommodated both split-fragment recognition and structure switching. Split probes detected SARS-CoV-2 cDNA and RNA fragments with LODs of 32.1 and 9.3 nM, respectively, extending the split-FAP approach^11^ to this DNA scaffold (**Fig. 3D, E**). Leveraging the structure-switching approach^67,34,68,43,37^, we replaced the stem of Pomelo-i with a transducer coupled to the L-arm aptamer 12-79. This construct was designed as a turn-on sensor, in which L-arm-induced stabilization of the recognition domain was expected to promote formation of the fluorogenic Pomelo-i fold. L-arm instead produced a concentration-dependent decrease in fluorescence, yielding a turn-off sensor with an LOD of 26 µM (**Fig. 3I, J**). This was the only turn-off response among the sensing architectures examined in this study. One plausible explanation for the inverted signal direction is that the 12-79 aptamer and the G-rich Pomelo-i core are coupled through the shared transducer, so that ligand-induced zippering of the aptamer stem shifts the equilibrium toward a conformation that binds TO1-biotin less well, rather than stabilizing the fluorogenic fold. Transferring the same design principle to another recognition element was not straightforward. An ATP-responsive^69^ construct designed using the same principle responded similarly to other nucleoside triphosphates in water and showed no detectable ATP response in SELEX buffer or DPBS (**Supplementary Fig. S19**). Together, these observations indicate that Pomelo-i can support structure-switching sensors, but both the efficiency and direction of signal coupling depend on interactions between the recognition, transducer, and reporter domains and therefore require empirical optimization.

The short length of sPomelo enabled a different mode of integration: its use as the reporter strand released during target-induced strand displacement. This design removes the need for covalent dye and quencher modifications while retaining the recognition mechanism of the original aptasensor. The SARS-CoV-2 spike protein sensor achieved an LOD of 4.3 nM, comparable to the 5.5 nM reported for our earlier FRET-based sensor using the same Apt2 recognition element^48^ (**Fig. 4D**). Adaptation to the glucose aptamer yielded an LOD of 4.0 mM, and scrambling the recognition loop abolished the response, supporting target-dependent signal generation (**Fig. 4G, H**). Neither Lettuce nor Corn produced a functional glucose sensor in the tested redesigns (**Fig. 4I** and **Supplementary Fig. S15**). These comparisons demonstrate that fluorogenic activity alone does not ensure compatibility with this architecture. Reporter length provides a possible explanation, although differences in folding, hybridization, and assembly may also influence performance.

The DNAzyme-based Li^+^ sensor extended this release-and-activation strategy to catalytic nucleic acid sensing, but with a sensitivity tradeoff. Following optimization, the sPomelo-based sensor achieved an LOD of 27.8 mM, approximately 12.6-fold higher than the reported 2.2 mM for the FRET-based 20-4 DNAzyme sensor^53^ (**Fig. 5B, C**). In the FRET-based sensor, cleavage restores fluorescence by separating the dye from the quencher. In the sPomelo-based sensor, the released strands must first assemble into an active complex with TO1-biotin before generating fluorescence. This additional assembly step may contribute to the lower sensitivity, particularly when only a small amount of substrate is cleaved. Rehybridization with complementary strands may also reduce the amount of reporter available for fluorescence generation. Crosstalk from K^+^ and Mg^2+^ in the selectivity panel (**Fig. 5D**) is unlikely to arise from either the reporter or DNAzyme catalysis^53^, since the fluorescence of sPomelo/TO1-biotin is invariant across the relevant concentration range (**Fig. 2B**). We instead attribute it to the several coupled hybridization equilibria on which this architecture depends, namely the stability of the enzyme-substrate duplex, release of sPomelo upon cleavage, its rehybridization with uncleaved substrate, and its assembly into the fluorogenic tetramer, each of which is sensitive to ionic strength. The approximately 20-fold reduction in reporter cost (**Supplementary Table S4**) makes this a useful proof of concept, but improved sensitivity and selectivity will be needed for broader application. Optimizing release and rehybridization, together with evaluating the brighter A12T variant, provides practical routes for further development.

Two methodological observations may also inform future D-FAP selection. Reducing the surface density of immobilized TO1-biotin permitted DNA recovery, highlighting target presentation as a variable in small-molecule SELEX. In addition, nanopore sequencing of an OE-PCR-elongated pool provided sufficient information to retrieve active candidates, at a sequencing cost of approximately $60, excluding library preparation. Although this approach offers less depth for characterizing rare families and fine-scale sequence variation, it was adequate for candidate identification from the enriched pool.

Together, these findings establish the Pomelo family as a set of DNA reporters suited to complementary sensing roles. Pomelo-i supports coupling between recognition and fluorogenic folding, while sPomelo enables a short releasable strand to carry the reporting function without covalent fluorophore labeling. The same intermolecular assembly that permits this compact format also imposes a concentration requirement and a modest dependence on K⁺ and Mg²⁺ at low concentrations. Defining and engineering those constraints will be central to improving performance, but the present results already demonstrate a practical route for converting multiple DNA sensing mechanisms into label-free fluorescence assays.

## MATERIALS AND METHODS

### SELEX

For each round of selection, a mixture of 600 pmol TO1-biotin (#G7955, Applied Biological Materials) and 2700 pmol biotin (#B4639, Sigma-Aldrich) was conjugated to 100 µL streptavidin-coated magnetic beads (#65001, Invitrogen) through overnight incubation at 4 °C. The beads were washed 3 times with SELEX buffer (5 mM MgCl_2_ in 1× DPBS, DPBS: #14190144, Gibco) before selection. An ssDNA library (IDT) containing a 50-nt random region (Round 0), or the enriched pool from previous selection rounds (Rounds 1-6), or the counterselection pool (Rounds 7-9) was co-incubated with the beads at 37°C for 30 min, followed by a rinse with SELEX buffer for 10 times. Aptamer candidates were eluted from the beads with 50 mM NaOH. The eluted DNAs were purified and concentrated through ethanol precipitation and amplified by PCR. The PCR cycle number for each round was monitored and optimized with a pilot small-scale amplification and urea-PAGE, to minimize overamplification and nonspecific products. Following large-scale PCR amplification, the products were purified with a kit (#28104, Qiagen) and treated with Lambda exonuclease (#M0262, NEB) to selectively degrade the phosphorylated strand and regenerate ssDNA for the next round of selection. Beginning at Round 7, counterselection was performed using biotin-functionalized magnetic beads prior to TO1-biotin selection to remove cross-reactive sequences.

### Counterselection

During Round 7-9, a counterselection step was added prior to the conjugation (i.e., performed before positive selection against TO1-biotin). Specifically, 2700 pmol biotin was conjugated to the streptavidin-coated magnetic beads through overnight incubation at 4 °C. The beads were washed 3 times with SELEX buffer. The enriched pool from previous selection rounds was co-incubated with the beads at 37 °C for 30 min. Non-binders were collected from the flow-through and used for a positive round of selection described above. A workflow of counterselection is shown in **Supplementary Fig. S2B**.

### Nanopore sequencing preparation and analysis

Sequences in Round 9 were elongated and amplified through OE-PCR with a pair of extended primers (60 nt and 57 nt, **Supplementary Table S1**) to meet the requirement for the nanopore sequencing service (Premium PCR) provided by Plasmidsaurus Inc. An agarose gel was used to check the products. The elongated pool was purified with the PCR purification kit before sending out for sequencing. Sequences in the resultant FASTQ file was truncated based on the position of the constant primer-binding regions to collect the randomized N50. These N50 sequences were clustered with a maximum Levenshtein distance of 7 (**Supplementary Fig. S3**). Within the clusters, strands were ranked based on their enrichment. All data analysis was done with Python.

### In-solution tests for fluorogenic aptamers

TO1-biotin was prepared as a 200 nM solution in the SELEX buffer and distributed into a Black half-area 96-well microplates (50 µL/well, #3694, Corning). 1 µL of 100 µM fluorogenic aptamer stocks was then added to each well for a target DNA concentration of 200 nM. A plate reader (Cytation5) was used to measure the fluorescence spectra (Ex: 470 nm, Em: 520-650 nm). The areas under curve (AUC) of the spectra were computed as the integrated fluorescence intensity and further normalized for comparison. Assays were performed individually for post-SELEX screening and in triplicate for truncation and mutation studies.

### Gel electrophoresis

20 µL of DNA solution was prepared in TAE/Mg^2+^ and/or TAE/Mg^2+^ with 10 mM K^+^ buffer at a concentration of 5 µM. Then the DNA solution was heated to 95℃ for 5 minutes, later moved to 4℃ for 30 minutes before loading to the gel. Native PAGE (nPAGE) containing 10% polyacrylamide (19:1 acrylamide/bisacrylamide) was run in a *Hoefer* SE 600 electrophoresis unit at 200 V at 4℃ in TAE/Mg^2+^ and TAE/Mg^2+^ with 10 mM K^+^ buffers. After electrophoresis, the gels were stained by Stains-All (Sigma), destained and scanned on an office HP scanner.

### Apparent dissociation constant (*k_d_^app^*) determination

To determine the apparent dissociation constant (*k_d_^app^*) of the Pomelo/ and sPomelo/TO1-biotin complexes, TO1-biotin was held constant at 200 nM and titrated against a serial dilution of Pomelo or sPomelo in the SELEX buffer. Assays were performed in triplicate in the aforementioned plates. Integrated fluorescence without normalization was used here and fitted to a one-site binding model to extract *k_d_^app^*. Reference *k_d_^app^* values for Lettuce, Mango II, 02a with TO1-biotin and Corn with DFHO (Lucerna) were taken from other reports^6,12,17,61^.

### Quantum yield determination

Fluorescence quantum yield (QY) was measured by a relative method using rhodamine 6G (R6G, #419010050, Thermo Scientific) in 100% ethanol as the reference standard (QY_r_ = 0.95). Because both fluorescence and absorbance were recorded by the plate reader, all measurements were carried out in a half-area clear plate (#655801, Greiner). The R6G standard was prepared as a two-fold dilution series. The Pomelo/, sPomelo/, and 02a/TO1-biotin samples were pre-mixed and prepared in the SELEX buffer (highest at 5 µM Pomelo with 500 nM TO1-biotin, diluting both components together). For each species, integrated fluorescence intensity was plotted against absorbance, and the quantum yield was calculated with the following equation, where m is the slope of the integrated-fluorescence-versus-absorbance plot and n is the refractive index of the solvent (n = 1.33 for aqueous SELEX buffer, 1.36 for ethanol):

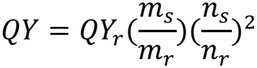

### K^+^ and Mg^2+^ dependency assay

The dependence of TO1-biotin activation on monovalent and divalent cations was assessed for each aptamer/TO1-biotin complex (Pomelo, sPomelo, Lettuce,02a and Mango II) at 1 µM and 100 nM, respectively, as well as 1 µM Corn with 5 µM DFHO. For K^+^ dependency, complexes were assembled in a KCl dilution series (highest at 16 mM), with 20 mM sodium phosphate buffer (SPB, pH = 6.8) as the baseline. For Mg^2+^ dependency, complexes were assembled in a two-fold MgCl_2_ dilution series (highest at 16 mM), with 1× DPBS as the baseline. All conditions were run in triplicate, and fluorescence intensity at each ion concentration was normalized to report the relative change across the titration.

### FAP/dye cross-reactivity and direct visualization

To compare activation of different fluorogens, Pomelo, sPomelo, Lettuce, 02a, Mango II, and Corn were incubated with TO1-biotin, DFHBI-1T (Lucerna), or DFHO in the indicated combinations. Each sample contained 20 µM FAP and 5, 10, 10 µM TO1-biotin, DFHBI-1T, or DFHO in the SELEX buffer supplemented with 100 mM KCl. For direct visualization, 200 µL of each complex was transferred to a 1.5-mL UV-transparent tube and illuminated using a UVM-57 handheld UV lamp (6 W, 302 nm). Images were acquired using a cell phone camera under identical illumination and exposure conditions. The displayed image was cropped and processed uniformly to remove visible debris and illumination reflections; the unprocessed image is provided in **Supplementary Fig. S11**. Direct visualization samples for Pomelo-i- and sPomelo-based sensors were prepared in a similar way described in the corresponding sections, with the following exceptions: (1) TO1-biotin concentrations were increased to 2 µM; (2) ‘+ target’ condition refers to the sample with the highest target concentration in the previously tested range. Raw photographs are provided in **Supplementary Fig. S13**.

### Excitation-emission matrices (EEM) collection and analysis

Three-dimensional excitation–emission matrices (EEMs) were acquired using a fluorometer (FluoroMax-4, Horiba) and a quartz cuvette (#16.100F-Q-10/Z15, Sterna Cells). Excitation and emission wavelengths were scanned from 400 to 800 nm in 5-nm increments. Both excitation and emission slit widths were set to 5 nm, and the integration time was 0.1 s^70^. Each measurement used 200 µL of sample containing 5 µM FAP and 0.5 µM TO1-biotin in SELEX buffer. Data were processed and visualized using a Python script, with both wavelength axes restricted to 450-600 nm for display. The excitation and emission peak wavelengths of each complex were determined from the corresponding EEM. EEMs of Pomelo/TO1-biotin, sPomelo/TO1-biotin, 02a/TO1-biotin, Lettuce/TO1-biotin and Mango II/TO1-biotin are shown in **Supplementary Fig. S7**.

### Split-Pomelo-based sensor for nucleic-acid detection

For each assay, the two fragments and TO1-biotin were pre-mixed in the SELEX buffer to final concentrations of 1 µM per fragment and 100 nM TO1-biotin. The mixture was distributed into wells, and 0.5 µL of serially diluted target cDNA or RNA fragment was spiked in. Fluorescence spectra were recorded after target addition. Integrated fluorescence was measured by calculating the AUC as previously described, whose baseline was subsequently removed with the equation (F-F_0_)/F_0_, where F_0_ represents the average of the fluorescence signal when spiking in the same volume of the buffer. The ssDNA response was fitted linearly, and the RNA response was fitted with a four-parameter logistic (4PL) model and an additional linear model at a lower concentration range.

### Structure-switching L-arm sensor assay

Sensors were assembled at 2 µM DNA probe and 200 nM TO1-biotin. L-arm (#A3913, Sigma-Aldrich) solutions with a series of concentrations were added to the sensors in triplicate to obtain the calibration curves. Fluorescence data were collected and processed as described in the section on split-Pomelo-based sensors, which were further fitted with a 4PL model and an extra linear model at the lower concentration range. Selectivity was evaluated against glutamine (#G1501, Sigma-Aldrich), arginine (#02003175, J.T. Baker Multi-Compendial/USP) and alanine (#05129, Sigma-Aldrich) at matched concentrations, and the responses were transformed into the percentage changes compared to the baseline. The sensor assays were performed in 10 mM SPB, pH = 7.

### sPomelo-based strand-displacement aptasensor assays

The spike aptamer Apt2^49^ was redesigned in its flexible lower stem and tails to enable partial hybridization with sPomelo. The redesigned aptamer and TO1-biotin were pre-mixed in the screening buffer (40 mM pH 7.5 Tris-HCl, 150 mM NaCl, 6 mM MgCl_2_, 2.5 mM CaCl_2_ and 2.5 mM KCl) to final concentrations of 1 µM aptamer and 100 nM TO1-biotin and distributed into wells. Recombinant SARS-CoV-2 spike protein (wild-type, #SPN-C52H3, Acro Biosystems) was serially diluted and added to each well and incubated at room temperature for 30 min, after which sPomelo was added to a final concentration of 1 µM. The assay was performed in duplicate. Fluorescence data were collected and processed as described in the section on split-Pomelo-based sensors, which were further fitted with a 4PL model and an extra linear model at the lower concentration range. Selectivity was evaluated against BSA (#A2153, Sigma-Aldrich) and lysozyme (#105281, Sigma-Aldrich) and reported as percentage changes. A similar design was applied to a glucose aptamer^50^ with the assay performed in the glucose aptamer buffer (50 mM pH 7.5 Tris-HCl, 500 mM NaCl, 10 mM KCl and 10 mM MgCl_2_), with the aptamer-sPomelo ratio optimized as described in **Results**. Lettuce- and Corn-based strand displacement aptasensors for glucose detection were redesigned to ensure that the glucose aptamer retained the binding affinity and can partially hybridized with the corresponding FAPs. In addition, the partial duplexes were ensured to have the same length (11 nt) and similar dissociation energies (**Supplementary Fig. S15**). Sequences are shown in **Supplementary Table S1**.

### sPomelo-DNAzyme Li^+^ sensing assay

The enzyme strand and the substrate strand were annealed at a 10× target concentration ([substrate] = 2 µM and [enzyme] varied) in the SELEX buffer, ramping down from 95°C to room temperature in two hours. The annealed mixture was diluted to 1× with 200 nM TO1-biotin and the SELEX buffer and distributed into the wells. 50 mM or a series of concentrations of LiCl at the same volume were spiked in depending on the goal of the assay. The plate was sealed, and the mixture was incubated for 16 hours at room temperature before collecting the fluorescence spectra. Fluorescence data were collected and processed as described in the section on split-Pomelo-based sensors, which were further fitted with a linear model. Selectivity was evaluated against KCl, NH_4_Cl, CaCl_2_ and MgCl_2_, and presented in percentage changes. All chemicals for this assay were purchased from Sigma-Aldrich.

### LOD calculation

Sensor data were fitted using a linear model or a 4PL model with GraphPad Prism 10. For data fitted with the latter response, an extra linear model was fitted at a selected lower concentration range. Using the fitted linear curve, the LOD was then determined by 3σ/slope.

### Co-fold structure prediction with AlphaFold 3

Three-dimensional models of tetrameric sPomelo in complex with the TO1-biotin dye were generated using AlphaFold 3^21^ v4, run locally with the official model parameters on the TACC (Texas Advanced Computing Center) Lonestar6 cluster. Each aptamer was supplied as a single DNA or RNA chain and the TO1-biotin dye as a ligand defined by its CCD code (i.e., HZD). Predictions were run with one model seed, yielding five samples; the top-ranked sample was used for all subsequent analysis. Prediction confidence was evaluated using the interface predicted TM-score (ipTM), taken as the primary metric for the aptamer-dye interface, together with the predicted TM-score (pTM) and the mean per-atom predicted local distance difference test (pLDDT), which are shown in **Supplementary Fig. S18**. PyMOL^58^ was used for visualization and figure generation.

## ACKNOWLEDGEMENTS

We thank Yu-An Kuo for initiating this project. We thank Shreestika Pradhan for her assistance in SELEX and her suggestions during the DNAzyme-based sensor troubleshooting. We thank Dr. Sapun Parekh for sharing the plate reader with us. We acknowledge the Texas Advanced Computing Center (TACC) at The University of Texas at Austin for providing HPC resources.

## Author Contributions

Y.H. and H.-C.Y. discussed and defined the project. H.-C.Y. and Y.L. supervised the project. Z.Y., Z.K. and Y.H. optimized the SELEX conditions. Y.H. and K.K.L. performed SELEX under the guidance of Z.Y., Y.W. and Y.L.. D.F.-A. and H.G. assisted in selection monitoring. Y.H. and H.G. prepared the pool for sequencing. Y.H. analyzed the sequencing results. A. performed the native PAGE experiments. Y.Z., Y.H. and D.F.-A. performed the in-solution validations, characterizations, and comparisons. D.F.-A. and Y.H. visualized the samples with UV. Y.H. designed the sensor constructs. Y.Z., W.-R.C. and D.F.-A. prepared buffers and performed the sensor assays. Y.H. performed the AF3 modeling. C.M. and A. revealed the oligomeric state of the aptamer and analyzed the AF3 predicted models. S.K., A.-T.N. and S.S. provided critical insights and contributed to the discussion. Y.L. provided equipment for the SELEX. Z.Y., Y.Z. and A. reviewed or revised the manuscript. Y.H. and H.-C.Y. wrote the article with editorial assistance from all co-authors. H.-C.Y. supervised the project.

## Data and materials availability

All data needed to evaluate the conclusions in the paper are present in the paper and/or the Supplementary Materials. Other data are available from the corresponding author upon reasonable request.

## Supplementary Materials

Supplementary Methods, Tables S1 to S4, Supplementary Figs. S1 to S19.

