## Supplementary Materials for "An ultrashort DNA fluorogenic aptamer as a reporter for diverse sensing applications"

[1]Department of Biomedical Engineering, University of Texas at Austin, Austin, TX, USA
[2]Department of Chemistry, University of Texas at Austin, Austin, TX, USA
[3]Department of Chemistry, Purdue University, West Lafayette, IN, USA
[4]Department of Molecular Biosciences, University of Texas at Austin, Austin, TX, USA
[5]Texas Materials Institute, University of Texas at Austin, Austin, TX, USA
*Corresponding author: tim.yeh@austin.utexas.edu

### Table of Contents


Supplementary Methods ... 3

Table. S1 Sequences used in this study ... 4

Table. S2 Nanopore sequencing read counts of selected sequences from Round 9 ... 9

Table. S3 Biophysical properties of selected FAP/dye panel ... 10

Table. S4 Cost comparisons between sPomelo- and FRET-based DNAzyme sensors. ... 10

Supplementary Figure 1 ... 11

Supplementary Figure 2 ... 12

Supplementary Figure 3 ... 13

Supplementary Figure 4 ... 14

Supplementary Figure 5 ... 14

Supplementary Figure 6 ... 15

Supplementary Figure 7 ... 16

Supplementary Figure 8 ... 17

Supplementary Figure 9 ... 18

Supplementary Figure 10 ... 19

Supplementary Figure 11 ... 20

Supplementary Figure 12 ... 21

Supplementary Figure 13 ... 22

Supplementary Figure 14 ... 23

Supplementary Figure 15 ... 24

Supplementary Figure 16 ... 25

Supplementary Figure 17 ... 25

Supplementary Figure 18 ... 26

Supplementary Figure 19 ... 28

References ... 29

### Supplementary Methods

#### Determination of TO1-biotin binding capacity of magnetic beads

50 µL magnetic beads were washed three times with SELEX buffer. TO1-biotin was added sequentially in 100-pmol increments, with each addition followed by incubation at 37 °C for 30 min. The flow-through from each incubation was collected as the “output,” and an equivalent amount of TO1-biotin without bead incubation served as the “input.” Input and output samples were complexed with 2 µM Lettuce, and fluorescence emission spectra were recorded from 540 to 580 nm with excitation at 490 nm using a fluorometer (ChronosDFD, ISS Inc., Champaign, IL). Bead saturation was assessed by the appearance of fluorescence above baseline in the output samples.

#### pH-dependent fluorescence intensity and lifetime measurements

A series of buffers spanning pH 3-9 was prepared to compare the pH stability of Pomelo/TO1-biotin and Mango II/TO1-biotin. Buffers were formulated at 2.5× without $K^+$ or $Mg^{2+}$ (100 mM buffering species) using sodium citrate/citric acid (pH 3-5), sodium phosphate dibasic/monobasic (pH 6-7), or Tris base adjusted with HCl (pH 8-9), then diluted to 1× and supplemented with 100 mM KCl and 1 mM $MgCl_2$; the final pH of each buffer was confirmed. Each aptamer/TO1-biotin complex (1 µM aptamer, 100 nM TO1-biotin) was assembled in the respective buffer and loaded in triplicate (50 µL per well). Steady-state fluorescence intensity was recorded on a plate reader, and fluorescence lifetimes were acquired from parallel 50-µL aliquots by a customized FLIM (fluorescence lifetime imaging) system, as described in our previous publications[1–3].

#### Serum stability assay

Human serum (#31876, Invitrogen) was diluted to 10% in the SELEX buffer. Pomelo or Mango II was combined with TO1-biotin in each serum dilution to final concentrations of 1 µM aptamer and 100 nM TO1-biotin, distributed into a microplate in triplicate (50 µL per well), and the fluorescence intensity was monitored over a 12-hour time course (Ex: 475 nm, Em: 530 nm).

#### Photostability measurement

Pomelo/TO1-biotin and Mango II/TO1-biotin complexes were prepared at 1 µM and 100 nM in the SELEX buffer. Samples were dropped on the coverslips, which were further placed on a 20× water-immersion objective (UPLSAPO20XW, Olympus) were used in the IX71 system. An LED illuminator and an sCMOS camera (ORCA-Flash 4.0, Hamamatsu) were used to illuminate the samples and record the fluorescence signals by recording the TIFF images every 0.1 s for a total of 50 s (green channel, Ex/Em: 480/40 nm, 535/50 nm). Measurements were performed using 5 replicate samples under identical illumination conditions. Fluorescence intensity at each time point was normalized to that at the time point 0 and expressed as percentages. Photostability was compared using the fraction of initial fluorescence retained over the illumination period.

**Table. S1 Sequences used in this study**

Flanking regions from the SELEX library were underlined. Color code: red, recognition element; green, T7 promoter; blue, transducers; purple, duplex regions with sPomelo; orange: mutated bases. Acronyms: OE-PCR, overlap extension PCR; L, left; R, right; SARS2, SARS-CoV-2; L-arm, L-argininamide; Pm, Pomelo; sPm, sPomelo; Ls, Lettuce; scr, scrambled.

| Name | Sequence |
| --- | --- |
| Other FAPs for comparison | |
| Lettuce[4,5] | GTCTTAGTAGGGATGATGCGGCAGTGGGCTTCGCAGAACAGTGTTTATTCTGCGAGGGGACTAAGAC |
| Mango II[6] | rCrArCrGrUrArCrGrArArGrGrArGrArGrGrArGrArGrGrArArGrArGrGrArGrArGrUrArCrGrUrGrC |
| 02a[7] | TATGTGGAGGGCAAGAGGGTGTTGATGGGGTCGGTGGGTCCTGCCCTCTCATCG |
| Corn[8] | rCrGrArGrGrArArGrGrArGrGrUrCrUrGrArGrGrArGrGrUrCrArCrUrG |
| SELEX | |
| SELEX library | CAAGACCTGACAACTCTAATCG N50 GAAGGGTCTTGCGAAGGA |
| Forward primer | CAAGACCTGACAACTCTAATCG |
| Reverse primer | /5Phos/CTATCCTTCGCAAGACCCTTC |
| Forward primer for OE-PCR | GATCGTACGATGCTAGTCAGATCGTACGTAGCTAGTCACAAGACCTGACAACTCTAATCG |
| Reverse primer for OE-PCR | GCTGATCGTACGATTGCAGTCGATGACGTACGTAGCCTATCCTTCGCAAGACCCTTC |
| Sequences enriched from SELEX (without flanking regions) | |
| 1-1 | GTTAAGGGGGGGGTGGGTGGGTTGTAGGAACGACGTTGAGGCGACACTAT |
| 1-2 | CGTTAAGGGGGGGTGGGTGGGTTGTAGGAACGACGTTGAGGCGACACTAT |
| 1-3 | TTAAGGGGGGGGGTGGGTGGGTTGTAGGAACGACGTTGAGGCGACACTAT |
| 2-1 | GCCCTTGGGTGTAGGGTGGGTGGGGGTGGTGGTGGTATCTAGCGGTGATT |
| 2-2 | GCCCTCGGGTGTAGGGTGGGTGGGGGTGGTGGTGGTATCTAGCGGTGATT |
| 2-4A | GCCCCTGGGTGTAGGGTGGGTGGGGGTGGTGGTGGTATCTAGCGGTGATT |
| 3-1 | GGGTGGGAGGGAGGGTGGATTAGATTGACTTAGACTCGGGTCGCGTGTCT |
| 3-2 | CGGGTGGAGGGAGGGTGGATTAGATTGACTTAGACTCGGGTCGCGTGTCT |
| 4-1 | GGGTGGGGGGGTGGGTACCTTGAAAAGTGAATTCGGTAAATTACGACTTT |
| 5-1 | GAGATGATCGGGGGGAGGGGGGGCGGGTTGTAGAGATTGACATTTAGCAT |
| 5-2 | CGAGATGATCGGGGGAGGGGGGGCGGGTTGTAGAGATTGACATTTAGCAT |
| 5-3A | AGATGATCGGGGGGAGGGGGGGGCGGGTTGTAGAGATTGACATTTAGCAT |
| 6-1 | GGGTGGGGGGGTGGGTGGTTAGTATTGGAAGTCCTACCTTCATTTAACTC |

| | |
|---|---|
| 7-1 | GTTAGCGACTGGGTGGGTGGGGGGGTTGGAGTCTACGGAATATAGCTCGG |
| 7-2 | CGTTAGCGACTGGGTGGGTGGGGGGGTTGGAGTCTACGGAATATAGCTCG |
| 8-1 | GCTACTATAAGACGGTTTGGGATGGGGGGGTTGGGACGTCTAACATGTGC |
| 10-1 | GTACTTGGGTGGGGGGGTGGGTTAAGAACGGTTGACCTACTGGGGTTTTT |
| 11-1 | GCTATATGGGTGGGGGGGCGGGTTGGTATGGCGGTTTAATGTGAATAAGA |
| 12-1 | GAGGCGCCTGCTCAGGGATGGGTGGGTGGGAAGAGCCAGTGCCATCATAA |
| 13-1 | GTATCGTTTGCGGGTGGGGGGGCGGGTATCAAGCGACTAATTTTGAATTG |
| 14-1 | GAAACAGTCGGGAGGGTGGGTGGGTAGACCTGTGGATATTTGTACTTAGT |
| 17-1 | GGGGGGGGCGGGTGGGTTTTCATTAGTATTGTCGGAAGGAATGATTTCCG |
| 18-1 | GCGAGCCCGTGGGATAGATCTGGGTGGGCGGGTGGGTAAAGCTATCACTT |
| 19-1 | GACGTCTTCTGTGGGTGGGTGGGGGGGTTAATGACGTACGTGTTCGTTTT |
| 30-1 | GTTATTAATAAACATGGGTGGGTGGGTGGGTATGTTCTTTAATGCGTCTC |
| 31-1 | GTGGGTGGGTGGGTGGGTACGGTTATAGTACTCCGACTTGTCAGTGTCAC |
| 37-1 | GCAAGGGAGGACCGTTTATCCCGCACTTTTGCTTCTACTTATTCGATTTC |
| 46-1 | GAAAGGGCGGGTGGTGGGTTCTGAGAGAGTTGTGTGTCCATGTCGTCTAG |
| Pomelo truncation | |
| Pomelo (5-1 with flanking regions) | CAAGACCTGACAACTCTAATCGGAGATGATCGGGGGGAGGGGGGGCGGGTTGTAGAGATTGACATTTAGCATGAAGGGTCTTGCGAAGGA |
| Pomelo-a | AAGACCTGACAACTCTAATCGGAGATGATCGGGGGGAGGGGGGGCGGGTTGTAGAGATTGACATTTAGCATGAAGGGTCTT |
| Pomelo-b | CTGACAACTCTAATCGGAGATGATCGGGGGGAGGGGGGGCGGGTTGTAGAGATTGACATTTAGCATGAAGG |
| Pomelo-c | CAACTCTAATCGGAGATGATCGGGGGGAGGGGGGGCGGGTTGTAGAGATTG |
| Pomelo-d | CAACTCTAATCGGAGATGATCGGGGGGAGGGGGGGCGGGTTGTAGAGTTG |
| Pomelo-e | ACAACTCTAATCGGAGATGATCGGGGGGAGGGGGGGCGGGTTGTAGAGATTGACATTTAGCATG |
| Pomelo-f | ACAACTCTAATCGGAGATGATCGGGGGGAGGGGGGGCGGGTTGTAGAGATTGA |
| Pomelo-g | ACAACTCTAATCGGAGATGATCGGGGGGAGGGGGGGCGGGTTGT |
| Pomelo-h | AATCGGAGATGATCGGGGGGAGGGGGGGCGGGTTGT |
| Pomelo-i | CTCTAATCGGAGATGATCGGGGGGAGGGGGGGCGGG |
| Pomelo-c splitting trials | |
| Pomelo-c1L | CAACTCTAATCGGAGATGATCGGG |
| Pomelo-c1R | GGGAGGGGGGGCGGGTTGTAGAGATTG |
| Pomelo-c2L | CAACTCTAATCGGAGATGATCGGGGG |
| Pomelo-c2R | GAGGGGGGGCGGGTTGTAGAGATTG |
| Pomelo-c3L | CAACTCTAATCGGAGATGATCGGGGGGA |

| | |
|---|---|
| Pomelo-c3R | GGGGGGGCGGGTTGTAGAGATTG |
| Pomelo-c4L | CAACTCTAATCGGAGATGATCGGGGGGAGG |
| Pomelo-c4R | GGGGGCGGGTTGTAGAGATTG |
| Pomelo-c5L | CAACTCTAATCGGAGATGATCGGGGGGAGGGG |
| Pomelo-c5R (sPomelo) | GGGCGGGTTGTAGAGATTG |
| Pomelo-c6L | CAACTCTAATCGGAGATGATCGGGGGGAGGGGGG |
| Pomelo-c6R | GCGGGTTGTAGAGATTG |
| Pomelo-c7L | CAACTCTAATCGGAGATGATCGGGGGGAGGGGGGGC |
| Pomelo-c7R | GGGTTGTAGAGATTG |

| Split-Pomelo-i-based SARS-CoV-2 cDNA/RNA sensor | |
|---|---|
| Pomelo-iTa_SARS2-R | TGTTTGTAATCAGTTTGCTCTAATGATCGGG |
| Pomelo-iTa_SARS2-L | GGGAGGGGGGGCGGGCTTGTCTGATTAGTTCCTGG |
| Pomelo-iTb_SARS2-R | TGTTTGTAATCAGTTTGCTCTAATGATCGGGGGGAGGG |
| Pomelo-iTb_SARS2-L | GGGGCGGGCTTGTCTGATTAGTTCCTGG |
| SARS2 target DNA | CCAGGAACTAATCAGACAAGGAACTGATTACAAACA |
| SARS2 target RNA[2] | rCrCrArGrGrArArCrUrArArUrCrArGrArCrArArGrGrArArCrUrGrArUrUrArCrArArArCrA |
| SARS2 target RNA template | TAATACGACTCACTATAGGGCCAGGAACTAATCAGACAAGGAACTGATTACAAACA |
| cSARS2 target RNA template | TGTTTGTAATCAGTTCCTTGTCTGATTAGTTCCTGGCCCTATAGTGAGTCGTATTA |

| Pomelo-i-based structure switching sensors | |
|---|---|
| L-arm aptamer 12-79[9] | ACCAGGGCAAACGGTAGGTGAGTGGT |
| Pomelo-i_L-arm_4nt | GATGATCGGGGGGAGGGGGGGCGGGACCAGGGCAAACGGTAGGTGAGTGGTCTCTAATC |
| Pomelo-i_L-arm_2nt | GATGATCGGGGGGAGGGGGGGCGGGCAGGGCAAACGGTAGGTGAGTGCTCTAATC |
| Pomelo-i_L-arm_0nt | GATGATCGGGGGGAGGGGGGGCGGGGGGCAAACGGTAGGTGAGCTCTAATC |
| Pomelo-iTa_L-arm_4nt | GGGAGGGGGGGCGGGACCAGGGCAAACGGTAGGTGAGTGGTCTCTAATGATCGGG |
| Pomelo-iTa_L-arm_2nt | GGGAGGGGGGGCGGGCAGGGCAAACGGTAGGTGAGTGCTCTAATGATCGGG |
| Pomelo-iTa_L-arm_0nt | GGGAGGGGGGGCGGGGGGCAAACGGTAGGTGAGCTCTAATGATCGGG |
| ATP aptamer[10] | ACCTGGGGGAGTATTGCGGAGGAAGGT |
| Pomelo-iT_ATP_1nt | GATGATCGGGGGGAGGGGGGGCGGGCTGGGGGAGTATTGCGGAGGAAGCTCTAATC |

| | |
|---|---|
| Pomelo-iT_ATP_2nt | GATGATCGGGGGGAGGGGGGGCGGGACTGGGGGAGTATTGCGGAGGAAGTCTCTAATC |
| Pomelo-iT_ATP_3nt | GATGATCGGGGGGAGGGGGGGCGGGACCTGGGGGAGTATTGCGGAGGAAGGTCTCTAATC |
| Pomelo-iT_ATP_4nt | GATGATCGGGGGGAGGGGGGGCGGGTACCTGGGGGAGTATTGCGGAGGAAGGTACTCTAATC |

| sPomelo-based strand displacement sensors | |
|---|---|
| Apt2 (SARS-CoV-2 S protein aptamer)[11] | ATTACCGATGGCTTGTTTGTAATGTAGGGTTCCGTCGGAT |
| sPm_Apt2 | ACAACCCGCCTGGCTTGTTTGTAATGTAGGGTTCCGGGCG |
| Glucose aptamer[12] | ACGACCGTGTGTGTTGCTCTGTAACAGTGTCCATTGTCGT |
| sPm_glucose | ACAACCCGCCCCGTGTGTGTTGCTCTGTAACAGTGTCCATTGGGCGG |
| sPm_scrglucose | ACAACCCGCCCTTCTGCGCAGTTGGATGTCGTTATGATTCCGGGCGG |
| Ls_glucose | CCTACTAAGACCGTGTGTGTTGCTCTGTAACAGTGTCCATTGTCTTA |
| Corn_glucose | CTCCTTCCACGCGTGTGTGTTGCTCTGTAACAGTGTCCATTCGTGGA |

| sPomelo mutation | |
|---|---|
| sPm-G15T | GGGCGGGTTGTAGATATTG |
| sPm-G7T | GGGCGGTTTGTAGAGATTG |
| sPm-T8A | GGGCGGGATGTAGAGATTG |
| sPm-T9A | GGGCGGGTAGTAGAGATTG |
| sPm-A16T | GGGCGGGTTGTAGAGTTTG |
| sPm-G3T | GGTCGGGTTGTAGAGATTG |
| sPm-A12T | GGGCGGGTTGTTGAGATTG |
| sPm-A12T-A16T | GGGCGGGTTGTTGAGTTTG |
| sPm-A12T-G15T | GGGCGGGTTGTTGATATTG |
| sPm-G15T-A16T | GGGCGGGTTGTAGATTTTG |
| sPm-A12T-G15T-A16T | GGGCGGGTTGTTGATTTTG |
| sPm-G15C | GGGCGGGTTGTAGACATTG |
| sPm-G19C | GGGCGGGTTGTAGAGATTC |
| sPm-ins1 | GGGCGGGTTGGTTGGAGATTG |
| sPm-ins2 | GGGGCGGGGTTGGTTGGAGATTG |

| sPomelo with Lithium DNAzyme | |
|---|---|
| Li DNAzyme 20-4 enzyme strand[13] | GTACGAGAGTCGATCAGCAACCGAGAACTGTAGTGG |
| Li DNAzyme 20-4 substrate strand[13] | CCACTACAGTTArGGGACTCTCGTAC |
| sPm_Li_2nt | CTCGATCAGCAACCGAGAACTGTAGTGG |
| sPm_Li_4nt | CCCTCGATCAGCAACCGAGAACTGTAGTGG |

| | |
|---|---|
| sPm_Li_5nt | GCCCTCGATCAGCAACCGAGAACTGTAGTGG |
| sPm_Li_6nt | CGCCCTCGATCAGCAACCGAGAACTGTAGTGG |
| sPm_Li_8nt | CCCGCCCTCGATCAGCAACCGAGAACTGTAGTGG |
| sPm_Li_substrate strand | CCACTACAGTTArGGGAGGGCGGGTTGTAGAGATTG |

**Table. S2 Nanopore sequencing read counts of selected sequences from Round 9**

Total reads = 13,495 after filtration. RPM, reads per million. Sequences are shown in **Table. S1**.

| Name | Cluster size | Reads | RPM | Rank | Notes |
|---|---|---|---|---|---|
| 1-1 | 31 | 178 | 13190.1 | 2 | |
| 1-2 | | 52 | 3853.3 | 3 | |
| 1-3 | | 26 | 1926.6 | 12 | |
| 2-1 | 26 | 197 | 14598.0 | 1 | |
| 2-2 | | 10 | 741.0 | 33 | |
| 2-4A | | 5 | 370.5 | 61 | |
| 3-1 | 9 | 38 | 2815.9 | 6 | |
| 3-2 | | 4 | 296.4 | 76 | |
| 4-1 | 5 | 31 | 2297.1 | 9 | |
| 5-1 | 5 | 29 | 2148.9 | 10 | i.e., Pomelo |
| 5-2 | | 4 | 296.4 | 76 | Tested after 5-1 was identified as the brightest species |
| 5-3A | | 2 | 148.2 | 130 | |
| 6-1 | 4 | 49 | 3631.0 | 4 | |
| 7-1 | 4 | 28 | 2074.8 | 11 | |
| 7-2 | | 12 | 889.2 | 26 | |
| 8-1 | 4 | 22 | 1630.2 | 15 | |
| 10-1 | 3 | 44 | 3260.5 | 5 | |
| 11-1 | 3 | 33 | 2445.4 | 7 | |
| 12-1 | 3 | 33 | 2445.4 | 7 | |
| 13-1 | 3 | 25 | 1852.5 | 13 | |
| 14-1 | 3 | 19 | 1407.9 | 17 | |
| 17-1 | 2 | 16 | 1185.6 | 19 | |
| 18-1 | 2 | 14 | 1037.4 | 22 | |
| 19-1 | 2 | 10 | 741.0 | 33 | |
| 30-1 | 1 | 24 | 1778.4 | 14 | |
| 31-1 | 1 | 20 | 1482.0 | 16 | |
| 37-1 | 1 | 12 | 889.2 | 26 | Non-G-rich |
| 46-1 | 1 | 9 | 666.9 | 37 | |

**Table. S3 Biophysical properties of selected FAP/dye panel**

Data sources are cited where applicable; uncited data were obtained in this study. FAP, fluorogenic aptamer; $k_d^{app}$, apparent dissociation constant; QY, quantum yield; Ex, excitation; Em, emission.

| Category | FAP | Dye | $k_d^{app}$ (nM) | QY | Ex peak (nm) | Em peak (nm) |
| --- | --- | --- | --- | --- | --- | --- |
| DNA | Pomelo | TO1-biotin | 948 | 0.46 | 505 | 525 |
| | sPomelo | | 7100 | 0.72 | 505 | 525 |
| | 02a[7] | | 140[7] | 0.67 | 510 | 545 |
| RNA | Mango II[14] | | 0.7[14] | 0.22[14] | 510 | 530 |
| DNA | Lettuce[4] | | 820[5] | 0.59[5] | 525 | 560 |
| | | DFHBI-1T | 350[4] | 0.109[4] | 455 | 505 |
| RNA | Corn[8] | DFHO | 70[8] | 0.25[8] | 505[8] | 545[8] |

**Table. S4 Cost comparisons between sPomelo- and FRET-based DNAzyme sensors.**

DNA/RNA oligo amounts were the guaranteed yield shown on the vender’s website. Volume per test = 50 µL. IDT, Integrated DNA Technologies, Inc.; ABM, Applied Biological Materials, Inc.

| Materials | Substrate strand | | Enzyme strand | | TO1-biotin | | Cost per test |
| --- | --- | --- | --- | --- | --- | --- | --- |
| Vendor | IDT | | | | ABM | | |
| sPomelo-based DNAzyme sensors (this report) | $38.74 | >15 nmol | $15.04 | >10 nmol | $375 | 250 µg | <$0.57 |
| | 100 pmol | | 200 pmol | | 7.49 ng | | |
| FRET-based DNAzyme sensors[13] | $316.64 | >1 nmol | $183.96 | >2 nmol | n/a | | <$11.60 |
| | 25 pmol | | 40 pmol | | | | |

### Supplementary Figure 1

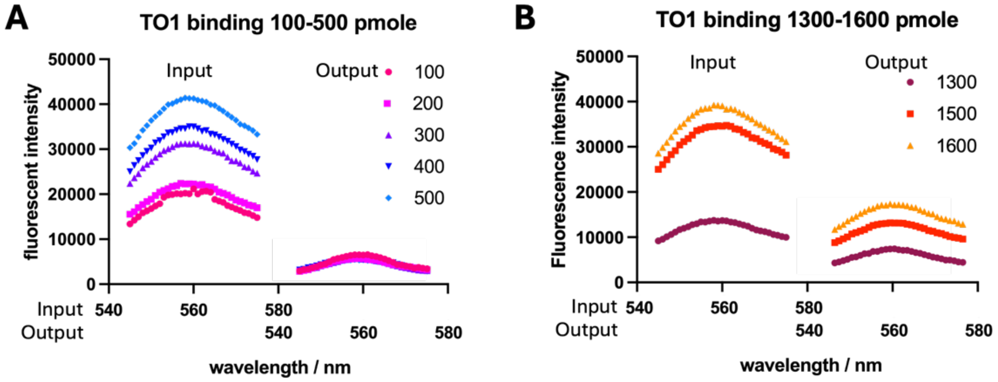


**Fig. S1. Binding capacity of the magnetic beads for TO1-biotin.** Fluorescence emission spectra of input and output samples measured using Lettuce as the reporter. TO1-biotin was loaded onto 50 µL of beads in successive 100-pmol increments. Output fluorescence rose above baseline at a cumulative loading of approximately 1,500 pmol, indicating the onset of bead saturation. The estimated capacity was 1,500-1,600 pmol per 50 µL of beads, consistent with the initial design of adding approximately 3,000-3,200 pmol for the 100 µL of beads used in each SELEX round, as described in the main text **Results**.

### Supplementary Figure 2

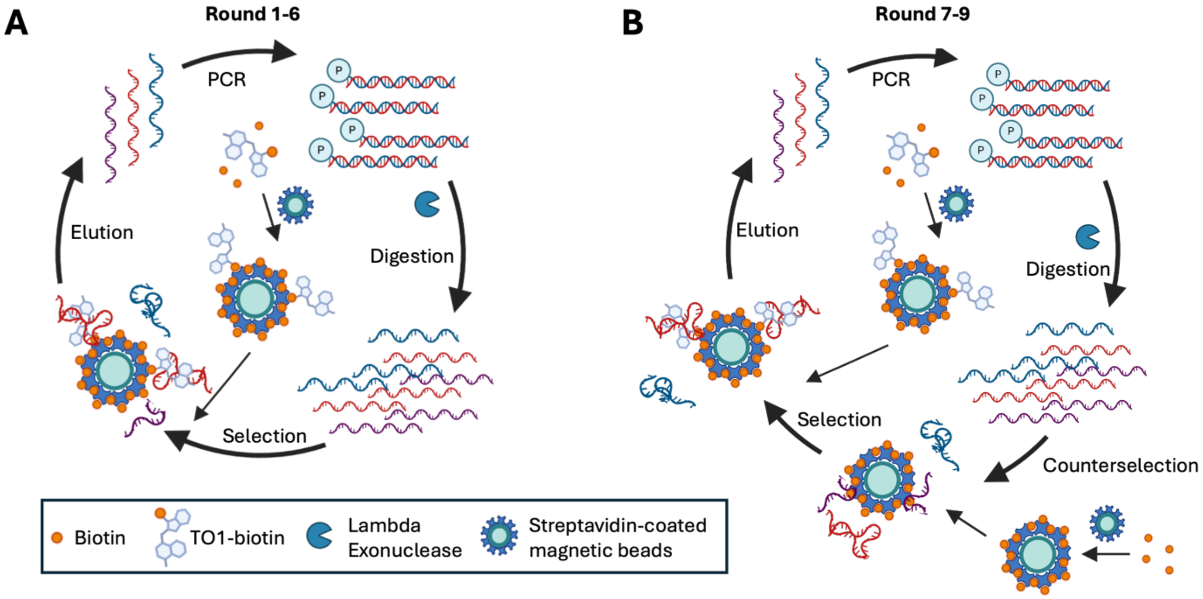


**Fig. S2. SELEX workflow including positive selection (Rounds 1-6) and counterselection (Rounds 7-9).** (**A**) Positive selection rounds enriched sequences binding TO1-biotin, biotin and beads. The same workflow is shown in main text **Fig. 1**. (**B**) Counterselection rounds removed sequences binding biotin and beads, followed by an enrichment of sequences binding TO1-biotin. The legend applies to both panels **A** and **B**. Refer to main text **Materials and Methods** for more details. Created with BioRender.com.

### Supplementary Figure 3

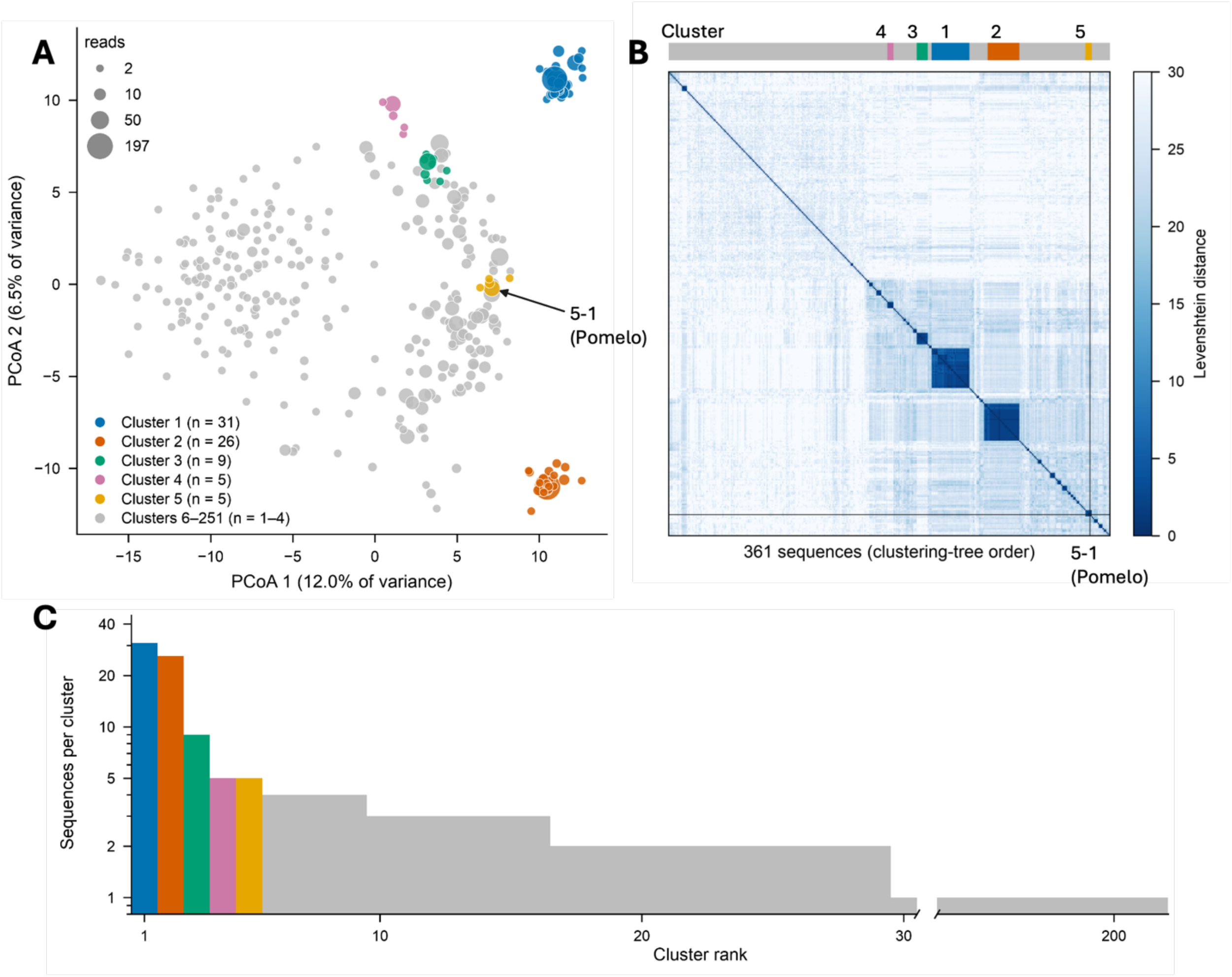


**Fig. S3. Levenshtein clustering of the Round 9 SELEX pool.** Of 19,377 round-9 nanopore reads, 13,495 carried both constant primer regions and yielded a 50-nt random region; the 361 unique sequences observed at least twice (1,979 reads) were clustered by pairwise Levenshtein distance using complete-linkage hierarchical clustering cut at a maximum within-cluster distance of seven, giving 251 clusters (222 singletons). Clusters are ranked by the number of unique sequences they contain; the five largest are colored and all remaining clusters are shown in grey throughout. (**A**) Principal coordinate analysis (PCoA) of the 361×361 Levenshtein distance matrix. Each point is a unique sequence, with area proportional to the square root of its read count; the first two coordinates capture 12.0% and 6.5% of the total variance. The arrow marks 5-1 (i.e., Pomelo), the brightest sequence in complex with TO1-biotin within the selected subset. (**B**) Pairwise Levenshtein distances between all 361 sequences, ordered by the clustering tree; darker blue indicates greater similarity. The color bar above the heatmap indicates cluster identity, using the same colors as (**A**). The block-diagonal structure reflects the clusters; crosshairs indicate 5-1 (i.e., Pomelo). (**C**) Number of unique sequences per cluster, ordered by rank. Cluster sizes fall from 31 and 26 sequences for clusters 1 and 2 to a single sequence for ranks 30-251. These analyses directly guided the selection of the in-solution validation subset, where representative sequences in each large cluster were included.

#### Supplementary Figure 4

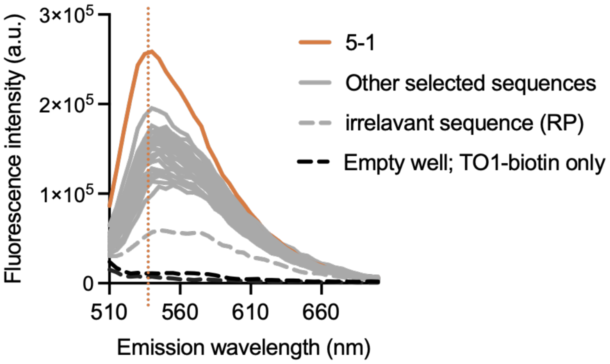



**Fig. S4. Raw fluorescence emission spectra from the in-solution validation of the 26 tested sequences.** 2 μM DNAs were mixed with 200 nM TO1-biotin in the SELEX buffer. The fluorescence was recorded immediately after mixing at room temperature with a plate reader. The brightest sequence in complex with TO1-biotin, 5-1, is colored in brown. All other sequences are colored in gray. The dotted vertical line indicates Em = 530 nm. Intensities were compared by calculating the areas under curve (AUCs) of each species with further normalization. The resultant bar chart was shown in main text **Fig. 1B**.

#### Supplementary Figure 5

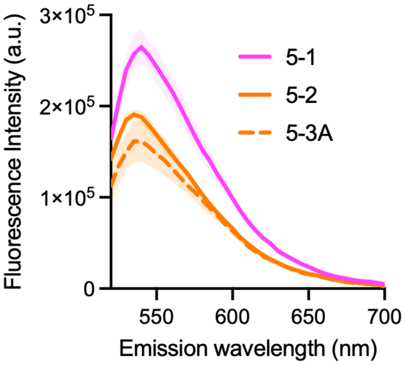



**Fig. S5. Extra in-solution validation for 5-1’s close relatives.** Experimental conditions were described in the caption of **Supplementary Fig. S4**. Sequences are listed in **Supplementary Table S1**. Among 5-1’s close relatives, it remained the brightest candidate, which was therefore selected for further investigation and termed Pomelo.

### Supplementary Figure 6

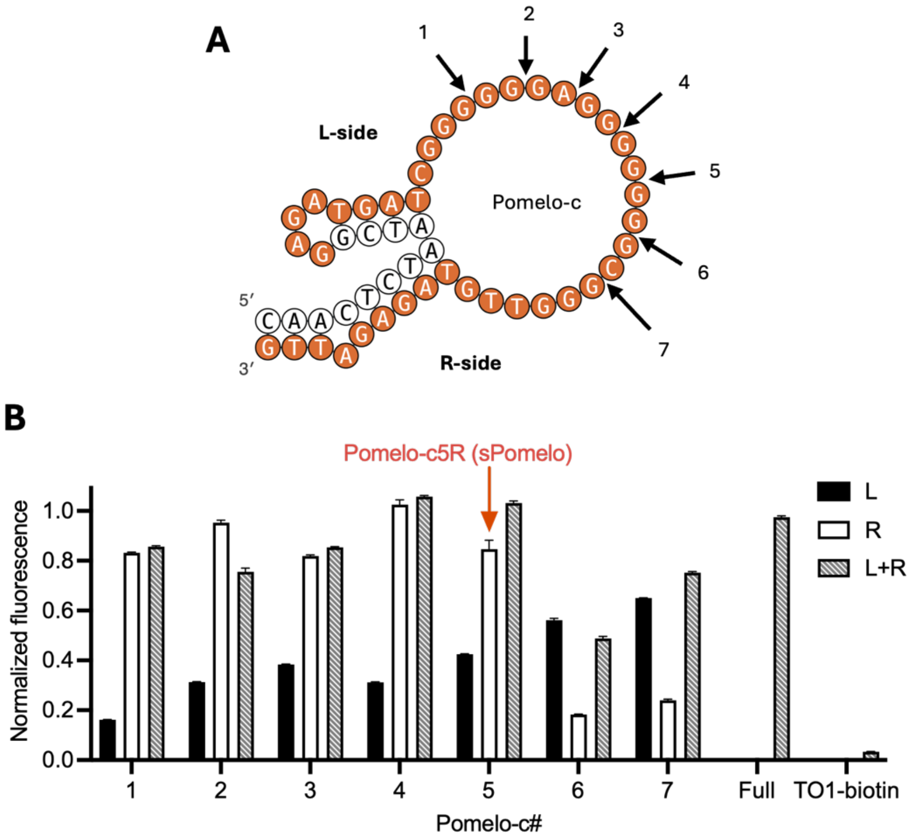


**Fig. S6. Discovery of sPomelo.** Potential splitting cleavage sites were scanned across Pomelo-c, for pairs of non-fluorescent fragments that would recover fluorescence upon reassembly. (**A**) The secondary structure of Pomelo-c, with the splitting sites indicated. The structure was predicted with mFold and rendered with AptaRender. White bases indicate the primer regions in the SELEX library. Sequences were in **Supplementary Table. S1**. (**B**) Every condition was tested with 3 replicates. Unexpectedly, we identified the 19-nt Pomelo-c5R, which retained approximately 85% of the fluorescence of Pomelo-c when the testing condition was complexing 1 µM DNA with 100 nM TO1-biotin in the SELEX buffer. Pomelo-c5R behaved as a self-sufficient minimal reporter, and was further termed sPomelo, as shown in main text **Fig. 1F**. The relative fluorescence varied with the DNA-to-fluorogen ratio in subsequent experiments, reflecting differences in oligomeric assembly, as shown in main text **Fig. 2D**, top.

### Supplementary Figure 7

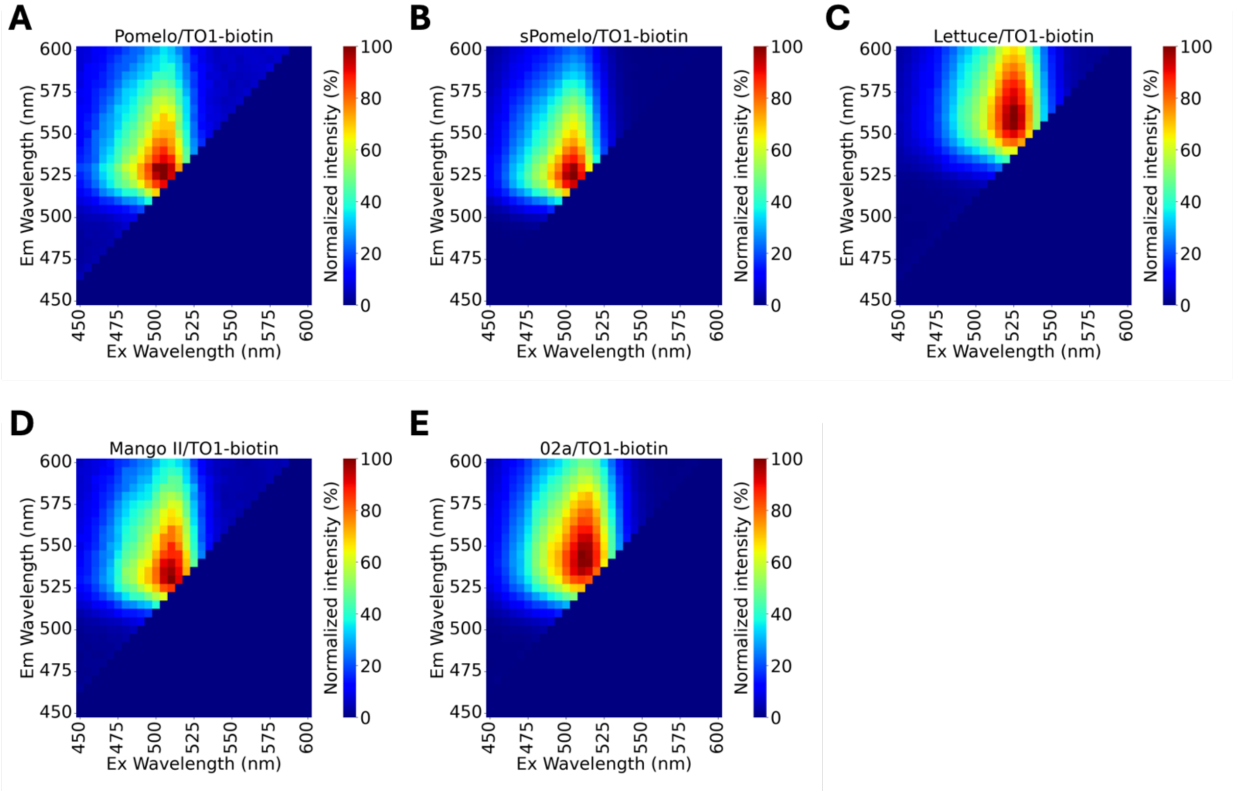


**Fig. S7. Excitation-emission matrices (EEMs) of a panel of FAP/dye complexes.** (**A**) Pomelo/TO1-biotin; (**B**) sPomelo/TO1-biotin; (**C**) Lettuce/TO1-biotin; (**D**) Mango II/TO1-biotin; (**E**) 02a/TO1-biotin. Fluorescence was normalized to the highest signal within each scan. More details are shown in main text **Materials and Methods**.

### Supplementary Figure 8

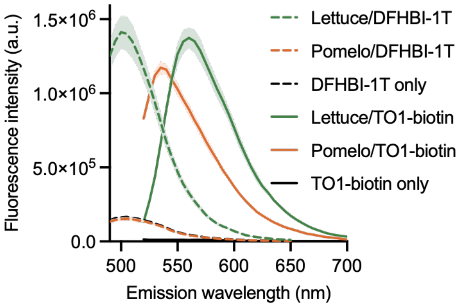


**Fig. S8. Quantitative assay showed Pomelo’s selectivity for TO1-biotin.** 2 µM Pomelo (orange) selectively activates 200 nM TO1-biotin (solid line), while its fluorescence in complex with 5 µM DFHBI-1T (dotted line) was approximately baseline (black) level. In contrast, 2 µM Lettuce (green) activates both 200 nM TO1-biotin and 5 µM DFHBI-1T, showing non-selectivity for both dyes. Each condition has three replicates. Shaded areas represent the standard deviations.

#### Supplementary Figure 9

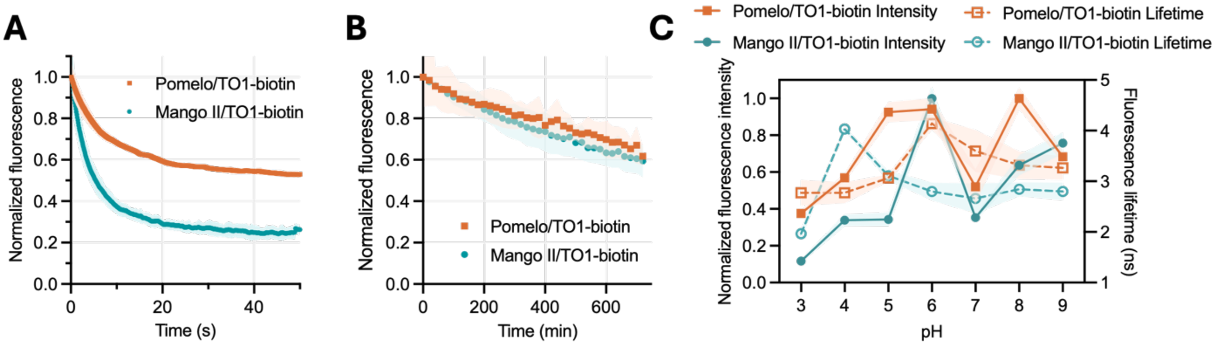


**Fig. S9. Stability comparisons for Pomelo/ and Mango II/TO1-biotin.** (**A**) Photostability assay. Pomelo/TO1-biotin exhibited greater photostability than Mango II/TO1-biotin. Pomelo/TO1-biotin’s fluorescence dropped by ~40% at the $20^{th}$ second, while Mango II/TO1-biotin dropped by ~70%. Both remained relatively steady after 20 s. Each condition had five replicates. (**B**) Serum stability assay. Pomelo/ and Mango II/TO1-biotin complexes showed similar stability in 10% serum, dropping by around 40% after 600 minutes. Each condition had three replicates. (**C**) pH stability assay. Compared to Mango II, Pomelo/TO1-biotin complex was more stable: at pH = 3, Mango II/TO1-biotin’s fluorescence dropped by 90%, while that of Pomelo/TO1-biotin dropped by 60%. In terms of fluorescence lifetime, Pomelo/TO1-biotin’s lifetime fluctuated within a 1-ns range, while that of Mango II/TO1-biotin was 2-ns. Each condition had three replicates. Shaded areas represent the standard deviation. Experimental designs of these assays were shown in **Supplementary Methods**.

### Supplementary Figure 10

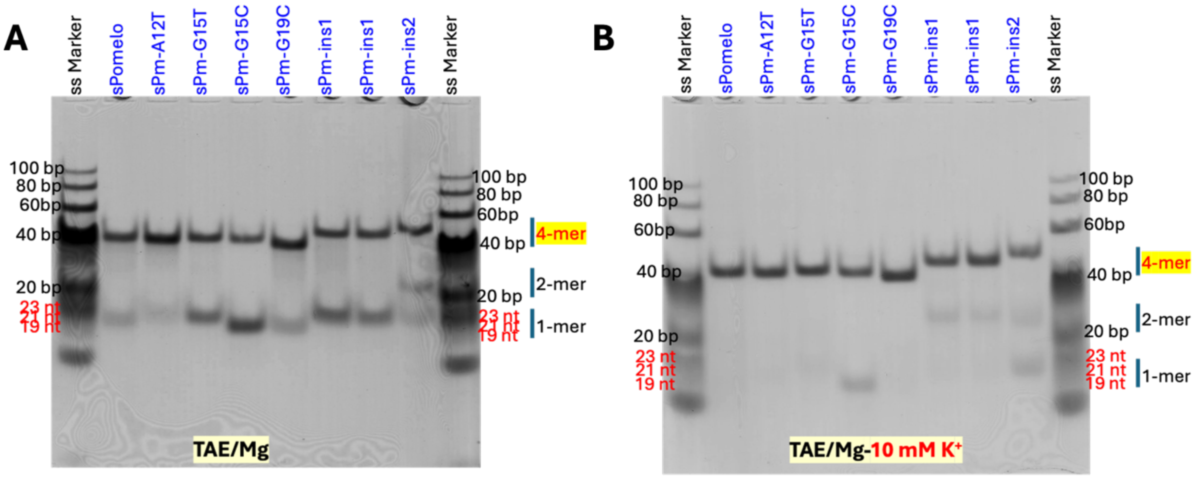



**Fig. S10. The uncropped gel images of sPomelo with/without $K^+$.** This is the raw image of main text **Fig. 2A**. Details are shown in main text **Materials and Methods**. Sequences were shown in **Supplementary Table. S1**.

### Supplementary Figure 11

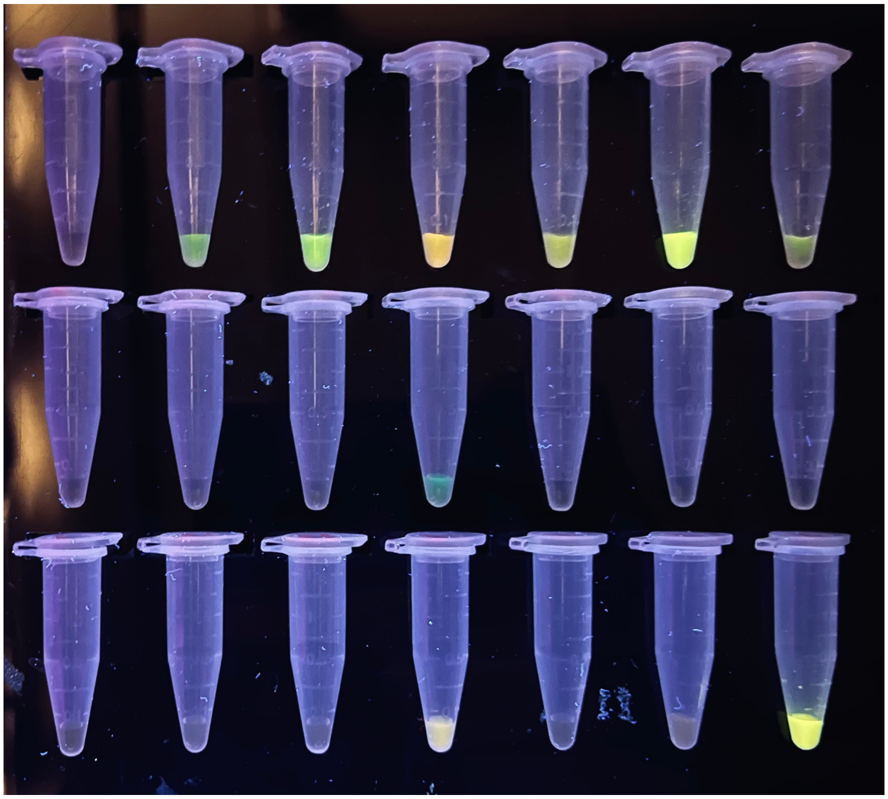

**Fig. S11. The unprocessed image of a panel of FAPs and three dyes under UV illumination.** This is the raw photograph of main text **Fig. 2E**. Post-processing included reflection and debris removal with Adobe Photoshop and cropping. Details are shown in main text **Materials and Methods**.

**Supplementary Figure 12**

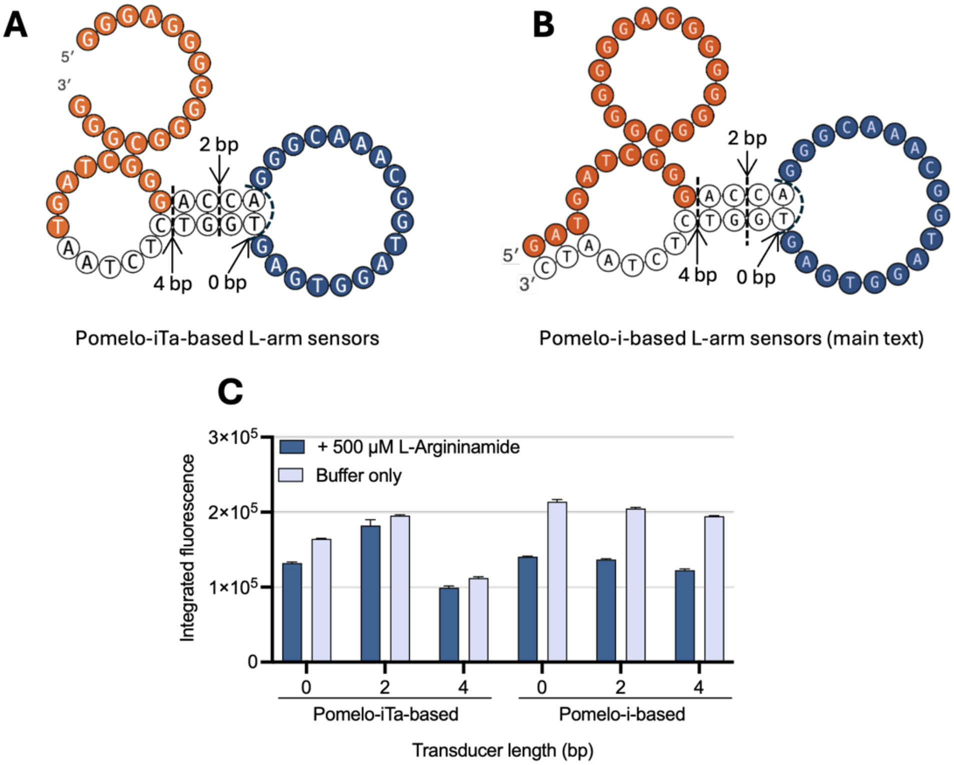



**Fig. S12. Structure-switching L-arm sensor designs based on Pomelo-i and Pomelo-iTa.** (**A**) and (**B**) show secondary structures of Pomelo-iTa-based designs and Pomelo-i-based designs, respectively. Structures were predicted with mFold[15] and visualized with AptaRender[16]. Various transducer lengths were indicated with arrows and dotted lines. Bases in TO1-biotin selection N50 region are highlighted in orange, and bases in L-arm aptamer 12-79’s[9] loop are highlighted in blue. (**C**) Pomelo-i-based designs were selected, and transducer length was optimized to 4 bp because this length produced the largest fluorescence difference. The tested transducers are shown in panel **B**. All conditions were tested with three replicates. These results showed that Pomelo-iTa-based L-arm sensors showed similar response pattern (turn-off) to that of Pomelo-i-based ones. More details on Pomelo-i-based L-arm sensors are described in main text **Fig. 3G-K**.

### Supplementary Figure 13

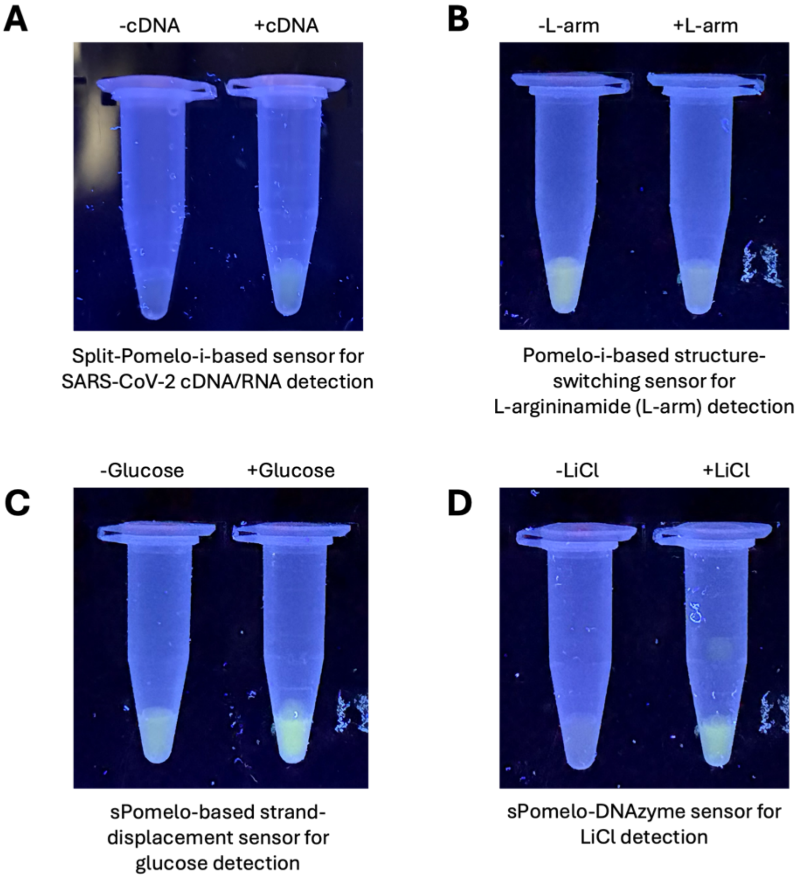



**Fig. S13. The unprocessed images of four different Pomelo-family-based sensors under UV illumination.** These are the raw photographs of main text (**A**) **Fig. 3F**; (**B**) **Fig. 3K**; (**C**) **Fig. 4J**; (**D**) **Fig. 5E**. Post-processing included reflection and debris removal with Adobe Photoshop and cropping. Details are shown in main text **Materials and Methods**.

### Supplementary Figure 14

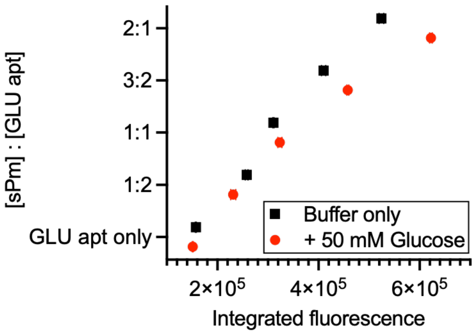


**Fig. S14. Optimization of the strand ratio for the sPomelo-based glucose sensor.** Glucose aptamer concentration was fixed to 2 µM, TO1-biotin concentration was fixed to 200 nM, and sPomelo concentrations were varied for the target ratio. Among all the tested ratios, a ratio of 2:1 was selected for its greatest fluorescence difference. All conditions were tested with three replicates. GLU apt, glucose aptamer; sPm, sPomelo.

### Supplementary Figure 15

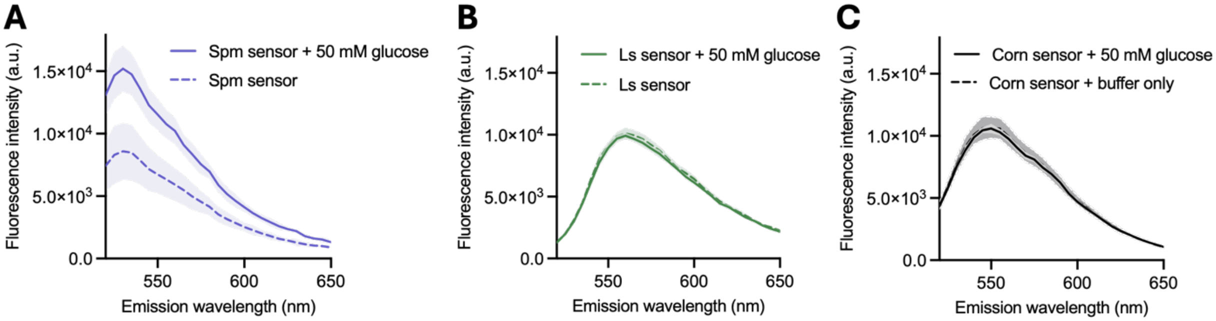


**D**

| Displaced FAP | dye | Duplex region | Duplex length | ΔG (kcal/mol) |
| --- | --- | --- | --- | --- |
| sPomelo (sPm) | TO1-biotin | 5’ ACAACCCGCCC 3’<br>3’ TGTTGGGCGGG 5’ | 11 bp | -25.61 |
| Lettuce (Ls) | | 5’ CCTACTAAGAC 3’<br>3’ GGATGATTCTG 5’ | | -15.99 |
| Corn | DFHO | 5’ CTCCTTCCACG 3’<br>3’ GTGGAAGGTGC 5’ | | -21.34 |

**Fig. S15. Application of various FAP/dye systems to the strand-displacement glucose sensor design.** (**A**) For the sPomelo-based strand displacement glucose sensor, introducing glucose increased the sensor’s fluorescence signal. In contrast, (**B**) and (**C**) Lettuce- and Corn-based strand displacement glucose sensors were not responsive to glucose addition. A combinatorial plot of panels **A** and **B** are shown in main text **Fig. 4I**. Each condition was tested in three replicates. Shaded areas represent the standard deviations. (**D**) Design details of the three sensors tested in panels **A-C**. ΔG of the duplex regions were predicted with the OligoAnalyzer™ Tool by IDT. FAP, fluorogenic aptamer. Complete sequences were in **Supplementary Table. S1**. These results highlight the suitability of the sPomelo-based system to work as the displacement strand in the strand-displacement sensor.

#### Supplementary Figure 16

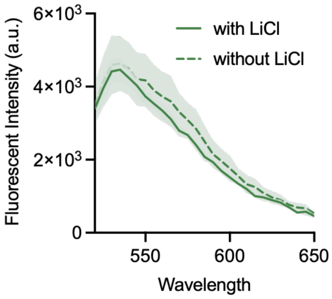


**Fig. S16. Lithium interference test on sPomelo.** Fluorescence of sPm_Li_substrate strand/TO1-biotin was measured in the presence and absence of LiCl, and was similar in both. This result showed that LiCl does not affect the interaction between the sPomelo core and TO1-biotin. Each condition was tested in duplicate. Shaded areas represent the standard deviation.

#### Supplementary Figure 17

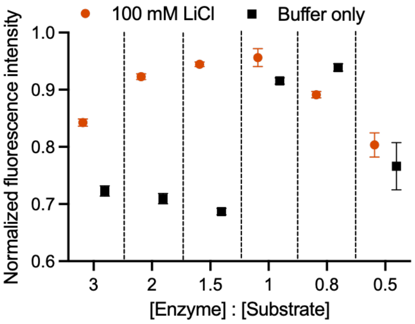


**Fig. S17. Optimization of the enzyme-to-substrate ratio of sPomelo-DNAzyme sensor for $Li^+$ detection.** The substrate strand’s concentration was fixed to 2 µM and we varied the concentration of enzyme strand (hybridization length = 6 nt) to match the target ratios. Dye concentration was fixed to 200 nM. This result showed that within the tested range, a ratio of 1.5 had the greatest fluorescence difference before and after adding the target. Each condition was tested in three replicates.

### Supplementary Figure 18

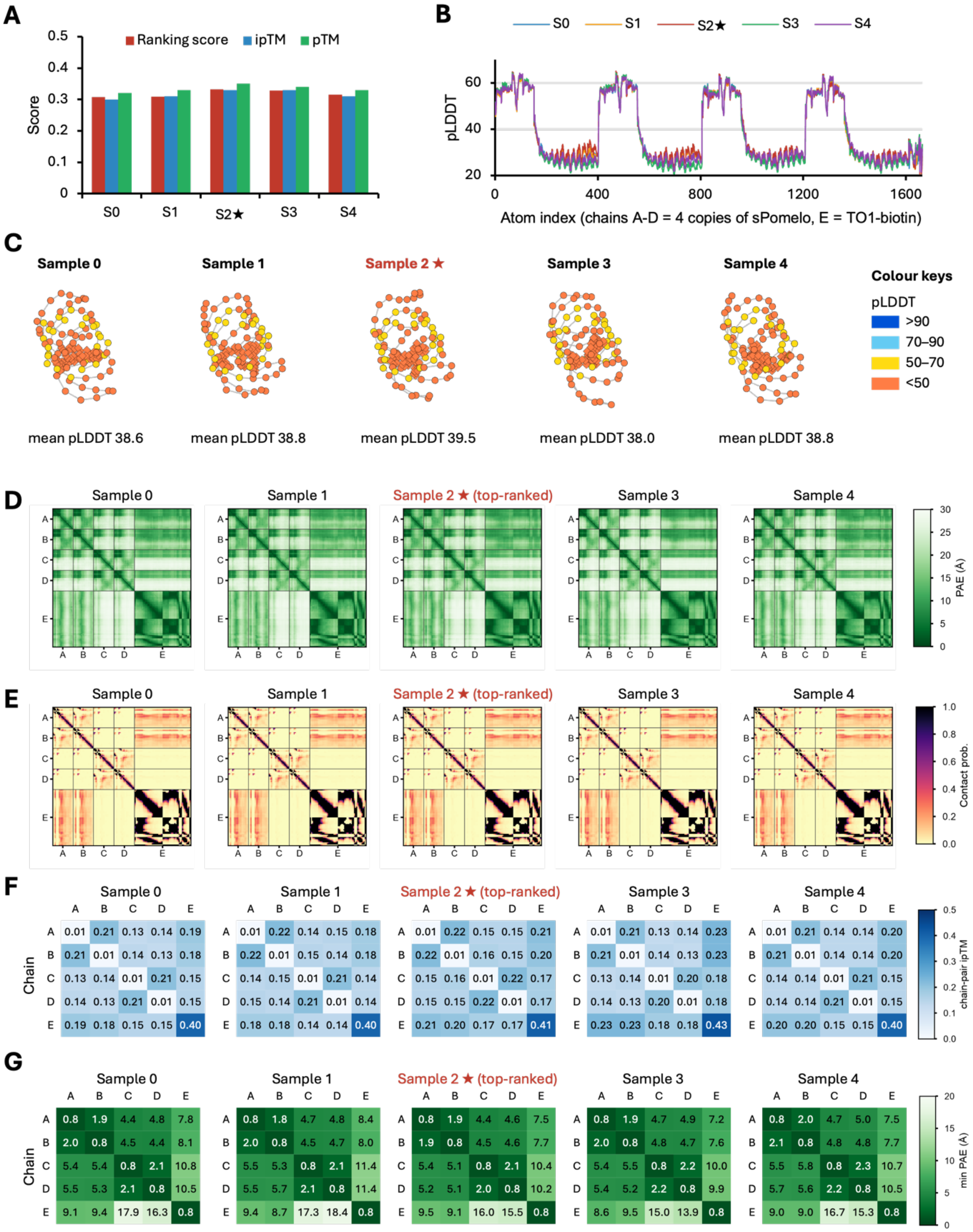

**Fig. S18. Complete AlphaFold 3**[17] **prediction of the tetrameric sPomelo/TO1-biotin complex.** AlphaFold 3 was run with four copies of the 19-nt sPomelo DNA (chains A-D) and one TO1-biotin ligand (chain E, CCD code HZD), using a single seed 42 that generated five diffusion samples (S0-S4). The top-ranked model S2 is labeled with a star and shown in the main text **Fig. 6**. (**A**) Global confidence metrics for each sample: ranking score (red), ipTM (blue) and pTM (green). The ranking score is the AlphaFold 3 combination of ipTM and pTM with a penalty for clashes and disorder. All values are well below the 0.8 threshold commonly used for high-confidence complexes, and the spread among samples is small. No sample contained steric clashes, and the fraction of disordered residues was 0 in every sample. (**B**) Per-atom pLDDT for all five samples overlaid (S0, blue; S1, orange; S2, red; S3, green; S4, purple). Atoms are indexed in file order. pLDDT is about 55-65 over roughly the first 150 atoms (approximately the first seven nucleotides, GGGCGGG) of each chain, then falls to about 20-35 over the remainder. The five samples closely agree. (**C**) The five predicted models, superposed on the DNA phosphorus atoms of S2 and viewed from the same orientation. DNA backbones are drawn through the P atoms (circles, grey lines) and the ligand heavy atoms are shown as diamonds. All atoms are colored by pLDDT. Mean pLDDT over all atoms is 38.6 (S0), 38.8 (S1), 39.5 (S2), 38.0 (S3) and 38.8 (S4). (**D**) Predicted aligned error (PAE, Å) for every token pair, for each sample. Rows are the scored token and columns the aligned token, ordered by chain (A-E); thin lines mark chain boundaries. Dark green indicates low expected error. Error is low along the diagonal blocks and high between chains, indicating that the relative placement of the four DNA chains and of the ligand relative to them is uncertain. The pattern is shared by all five samples. (**E**) Predicted contact probability between every token pair, for each sample, in the same chain-ordered layout as in panel **D**. Contacts are confined mainly to sequence-local positions along the diagonal and within the ligand, with weak and diffuse signal between the ligand (TO1-biotin) and chains A and B (first two copies of sPomelo). (**F**) Chain-pair ipTM matrices. The diagonal gives the chain's own pTM-type score: 0.01 for each DNA chain and 0.40-0.43 for TO1-biotin (chain E). Off-diagonal values are highest for A-B and C-D (0.20-0.22), the likely paired strands, and lower for the remaining DNA-DNA pairs (0.13-0.16). DNA/ligand values are 0.14-0.23. (**G**) Chain-pair minimum PAE matrices (Å; same layout as panel **F**). The smallest values are between A and B (1.8-2.0) and between C and D (2.0-2.3), then between the two DNA pairs (4.4-5.8). The ligand is placed with a minimum PAE of 7.2-11.4 Å relative to chains A-D, and the entries for the ligand as the scored chain against chains C and D are largest (13.9-18.4 Å).

### Supplementary Figure 19

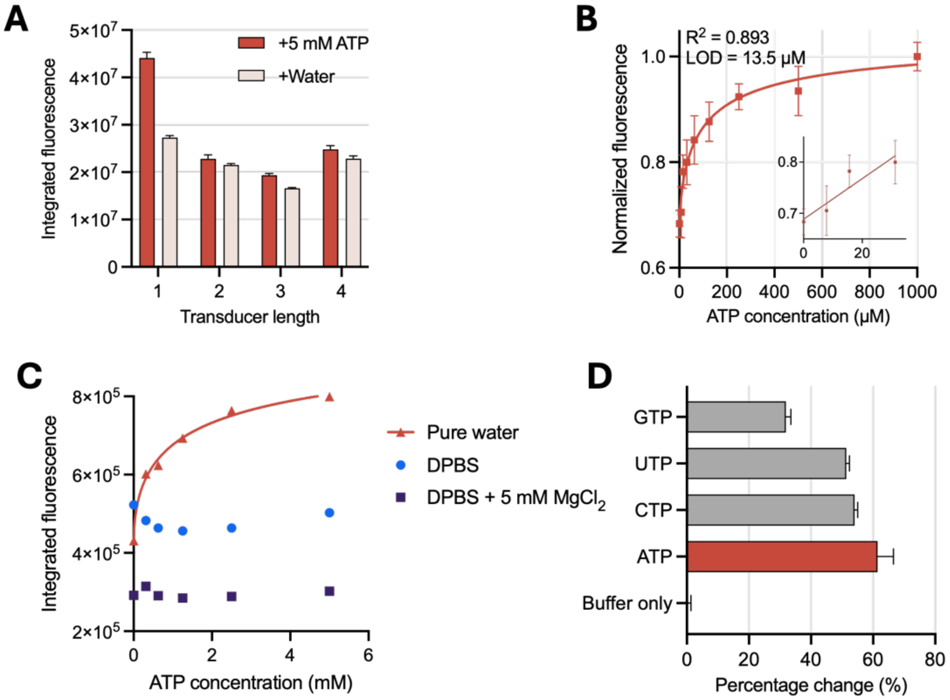


**Fig. S19. Pomelo-i-based structure-switching ATP sensor.** (**A**) The Pomelo-i-based structure-switching ATP sensor has a turn-on fluorescence response to ATP in water. The transducer length was optimized to 1 nt. (**B**) The sensor responses were fitted as described in main text Materials and Methods. Limit of detection (LOD) was determined to be 13.5 µM. (**C**) The sensor only worked in pure water. (**D**) The sensor had a non-specific fluorescence response to all four nucleoside triphosphates (NTPs). Each condition was tested with three replicates, except for the test in panel C. Sequences for this test were in **Supplementary Table. S1**. These results suggest that unlike the L-arm sensor shown in main text **Results**, this Pomelo-i-based structure-switching ATP sensor was not functional, and there are limitations to combining Pomelo-i with recognition elements for small molecule detection. This is discussed further in main text **Discussion**.

(11) Liu, X.; Wang, Y.; Wu, J.; Qi, J.; Zeng, Z.; Wan, Q.; Chen, Z.; Manandhar, P.; Cavener, V. S.; Boyle, N. R.; Fu, X.; Salazar, E.; Kuchipudi, S. V.; Kapur, V.; Zhang, X.; Umetani, M.; Sen, M.; Willson, R. C.; Chen, S.; Zu, Y. Neutralizing Aptamers Block S/RBD-ACE2

Interactions and Prevent Host Cell Infection. *Angewandte Chemie International Edition* **2021**, *60* (18), 10273–10278. https://doi.org/10.1002/anie.202100345.

(17) Abramson, J.; Adler, J.; Dunger, J.; Evans, R.; Green, T.; Pritzel, A.; Ronneberger, O.; Willmore, L.; Ballard, A. J.; Bambrick, J.; Bodenstein, S. W.; Evans, D. A.; Hung, C.-C.; O’Neill, M.; Reiman, D.; Tunyasuvunakool, K.; Wu, Z.; Žemgulytė, A.; Arvaniti, E.; Beattie, C.; Bertolli, O.; Bridgland, A.; Cherepanov, A.; Congreve, M.; Cowen-Rivers, A. I.; Cowie, A.; Figurnov, M.; Fuchs, F. B.; Gladman, H.; Jain, R.; Khan, Y. A.; Low, C. M. R.; Perlin, K.; Potapenko, A.; Savy, P.; Singh, S.; Stecula, A.; Thillaisundaram, A.; Tong, C.; Yakneen, S.; Zhong, E. D.; Zielinski, M.; Žídek, A.; Bapst, V.; Kohli, P.; Jaderberg, M.; Hassabis, D.; Jumper, J. M. Accurate Structure Prediction of Biomolecular Interactions with AlphaFold 3. *Nature* **2024**, *630* (8016), 493–500. https://doi.org/10.1038/s41586-024-07487-w.
